# Malpighian tubule endosymbionts drive tick blood digestion through revolving nitrogen toxicity

**DOI:** 10.64898/2026.12.07.771835

**Authors:** Wenbo Zeng, Yumo Li, Chuhan Liang, Lifeng Du, Hong Zhou, Rongjun Zhang, Minbiao Ji, Jingwen Wang

## Abstract

As the primary organs of nitrogenous waste excretion in arthropods, Malpighian tubules (MTs) harbor diverse microbial communities, yet the functional roles of these symbionts remain largely unclear. Although ticks carry obligate *Coxiella*-like endosymbionts (CLEs) within their MTs, how CLEs shape host renal physiology and systemic metabolism is unknown. Here, we show that antibiotic-mediated clearance of CLEs in the hard tick *Haemaphysalis longicornis* leads to MTs hypertrophy, complete blockade of blood digestion, developmental arrest, and mortality. This tubular hypertrophy results from a failure in guanine synthesis, which is required to convert toxic metabolic ammonia into insoluble guanine for excretion. Specifically, CLEs fuel ticks de novo purine biosynthesis by supplying folate. Symbiont depletion drives systemic ammonia accumulation, triggering severe oxidative stress and DNA damage in both the MTs and the midgut (MG). This cellular distress impairs MG digestive protease activity, thereby disrupting blood-meal processing. Furthermore, pharmacological inhibition of tick glutamine synthetase, which coordinates early ammonia assimilation required for purine synthesis, disrupts nitrogen clearance and exhibits potent, target-based acaricidal activity. These findings define a vital symbiont–folate–purine metabolic axis that couples microbial nutrient provisioning to host nitrogen excretion, establishing the disruption of excretion pathways as a promising target for next-generation vector control.

## Introduction

Malpighian tubules (MTs) serve as the principal renal and osmoregulatory organs of insects and terrestrial arthropods^1^. By actively transporting ions and organic solutes from the hemolymph into the tubular lumen, MTs establish osmotic gradients that drive fluid secretion and metabolic waste elimination, generating primary urine that is further refined by the hindgut prior to excretion^2,3^. These renal functions are especially critical for hematophagous arthropods, which confront extreme physiological and metabolic stress upon ingesting a blood meal^4^. Blood feeding introduces an acute excess of water and electrolytes alongside a massive protein load that generates an exceptionally high metabolic nitrogen burden during digestion^4,5^. In rapid feeding insects, such as mosquitoes and triatomine bugs, MTs initially drive rapid post-prandial diuresis to eliminate excess Na^+^, K^+^, Cl^−^ and water within hours of feeding^3,4,6^. Subsequently, MTs function shifts towards detoxifying metabolic by-products and clearing nitrogenous wastes^7,8^. Because the catabolism of protein-rich blood yields substantial cytotoxic intermediates and amino nitrogen, these metabolic by-products must be efficiently assimilated or converted into non-toxic, excretable compounds^5,8^. Consequently, tight coordination between nitrogen turnover and MTs physiology is essential for successful blood meal processing and post-feeding development.

Beyond host-intrinsic transport and detoxification pathways, accumulating evidence indicates that arthropod MTs frequently harbor microbial communities. In donaciine leaf beetles, MTs host the endosymbiont *Candidatus Macropleicola*, which assists pectin degradation in adults and synthesizes essential amino acids and riboflavin for larvae^9^. Similarly, MTs serve as symbiotic niches for *Acetobacter tropicalis* in the olive fruit fly (*Bactrocera oleae*), *Asaia* spp. in the leafhopper (*Scaphoideus titanus*), and *Pseudomonas* spp. in the malaria mosquito (*Anopheles stephensi*)^10–12^. Although these associations demonstrate that MTs provide conserved niches for bacterial persistence, current research has focused primarily on microbial tissue tropism and transmission route. In contrast to the well-characterized metabolic cooperation between hosts and their microbes in digestive tracts and specialized bacteriomes, the functional contributions of MT-associated symbionts to host renal physiology and systemic waste homeostasis remain fundamentally unresolved.

Ticks, obligate blood-feeding ectoparasites, are major vectors of human and animal pathogens, rivaling mosquitoes in their public health and veterinary significance. Unlike rapidly feeding insects, hard (ixodid) ticks undergo prolonged blood feeding over days to weeks, ingesting blood meals exceeding 100-fold their unfed body mass and digesting them over weeks post-engorgement^13,14^. Ticks also diverge fundamentally from insects in their nitrogen excretion pathways. Rather than excreting uric acid, ticks accumulate and excrete purine-rich waste, primarily guanine, along with xanthine, which are generated in the MTs and concentrated in the rectal sac prior to excretion^15–17^. Despite the central role of tick MTs in purine formation, the metabolic mechanisms that assimilate cytotoxic protein-derived nitrogen into excretory purines remain poorly understood^16^ . Intriguingly, maternally inherited, obligate *Coxiella*-like endosymbionts (CLEs) densely colonize the MTs of diverse hard and soft tick species, including *Rhipicephalus sanguineus*, *R. turanicus*, *R. haemaphysaloides*, *H. longicornis*, *Dermacentor silvarum*, *Ixodes ricinus*, *I. woodi*, *I. hexagonus*, *D. marginatus*, *Ornithodoros maritimus* and *O. moubata*^18^. CLEs are widely recognized as nutritional mutualists that compensate for the nutritional deficiencies of vertebrate blood by synthesizing B vitamins. Their depletion severely compromises tick growth, survival, and fecundity^19–21^. However, their widespread and persistent localization within MTs raises the possibility that these symbionts contribute directly to the metabolic functions of this excretory organ. Whether MT-resident symbionts participate in host nitrogen metabolism, however, remains unknown.

Here, we uncover an obligate host–symbiont metabolic partnership that underpins renal nitrogen detoxification in the hard tick *H. longicornis*. Antibiotic depletion of CLEs causes severe MTs hypertrophy, molting arrest and mortality. Mechanistically, CLEs drive *de novo* guanine synthesis in mutualistic collaboration with the tick through folate provisioning. Disruption of this host–microbe metabolic cooperation halts guanine production, resulting in systemic ammonia accumulation, *s*evere oxidative tissue injury in both MTs and MG, and digestive failure. Pharmacological inhibition of the enzyme responsible for early ammonia clearance disrupts nitrogen excretion and displays potent acaricidal activity.

## Result

### CLEs Maintain MT Homeostasis to Support Tick Ecdysis

In the hard tick *H. longicornis*, obligate CLEs reside predominantly within the ovaries and MTs^22^. As nymphal ovaries are not yet developed, the MTs serve as their principal symbiotic niche. To investigate the role of CLEs in the MTs, we administered tetracycline (TET), previously shown to preferentially remove CLEs in *H. longicornis*^23^ to engorged nymphs via anal pore microinjection and monitored subsequent physiological dynamics until 14-day post engorgement when ticks finished molting (Figure 1A). Quantifying CLEs levels in MTs four days post-treatment revealed that TET administration significantly depleted CLEs abundance by 98.07% relative to saline-injected controls (Figure 1B), as confirmed by fluorescence in situ hybridization (Figure 1C). In contrast, the abundances of *Streptomyces* and *Pseudomonas*, the second and third most prevalent commensal bacteria, respectively, remained unaffected (Figures 1D, 1E and S1A), indicating that TET treatment preferentially depleted CLEs without substantially perturbing other bacterial populations. Phenotypically, CLEs-depleted nymphs completely failed to digest their blood meals. By 2 to 10 days post-treatment, when control nymphs exhibited characteristic body whitening and apolysis (new cuticle formation) in preparation for ecdysis, the MGs of TET-treated ticks remained distended with undigested blood (Figure 1F). Ultimately, while control ticks molted successfully by 14 days post-treatment, TET-treated nymphs succumbed to developmental arrest and died (Figures 1G and 1H). To verify that these developmental deficits were specifically attributable to CLEs clearance rather than general microbiome depletion, we treated repleted nymphs with a cocktail of penicillin, streptomycin, and gentamicin (PSG), which has no effect on CLEs^23^. PSG administration selectively reduced *Streptomyces* and *Pseudomonas* abundances by 71.17% and 40.65%, respectively, while leaving CLEs levels stable (Figures S1B to D). PSG-treated ticks developed and molted normally (Figures S1E and 1F), establishing CLEs as essential regulators of post-engorgement tick development.

**Figure 1.**
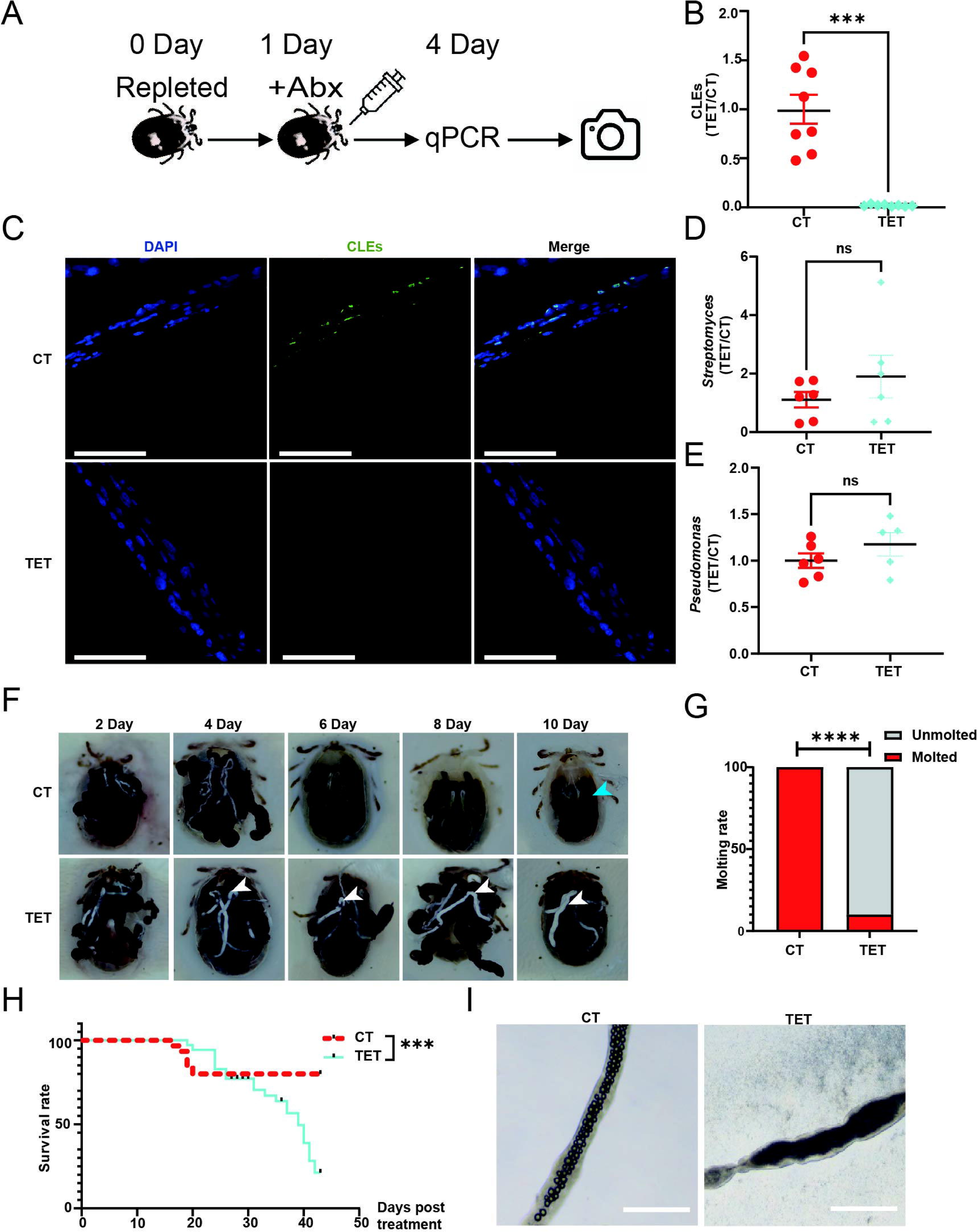
CLEs removal leads to developmental arrest and MTs dilation in nymphal ticks. (A) Schematic of experimental design for antibiotic treatment via injection. (B, D and E) Fold change of CLEs (B), *Streptomyces* sp. (D) and *Pseudomonas* sp. (E) in the 0.9% NaCl (CT)- and TET-treated groups at 4 days post-injection. The abundance of CLEs (B), *Streptomyces* sp. (D) and *Pseudomonas* sp. (E) in TET group was normalized to that in controls. Each dot represents one pooled sample of MTs from 10 ticks. Data are presented as mean ± SEM (B, n = 8; D, n = 6; E, n = 5∼ 6). (C) FISH analysis of CLEs (green) in the MTs from Control (CT) and TET-treated nymphs. Nuclei were stained with DAPI (blue). Scale bar, 100 μm. (F) Morphology of engorged control and TET-treated nymphs from 2 to 10 days post-treatment. The cuticle was removed to facilitate visualization of internal tissues. White arrow heads indicate abnormal dilated MTs, whereas blue arrow heads indicate newly formed cuticle during molting. (G) Molting rates of engorged control and TET-treated nymphs at 14 days post-treatment. (H) Tick survival rates following treatment across 42 days. (I) Bright-field microscopic observation of MTs 4 days after TET treatment. Scale bar, 500 μm. Statistical significance was assessed by student *t*-test in B, D and E, Fisher’s exact test in G and log rank (Mantel–Cox) test in H. *** p < 0.001, **** p < 0.0001. ns, not significant.

In addition to developmental defects, CLEs depletion caused progressive and pronounced dilation of the MTs, accompanied by the accumulation of opaque, whitish material within their lumens (Figure 1F). This phenotype was absent in PSG-treated ticks (Figure S1E). Microscopic analysis revealed that CLEs depletion disrupted the characteristic organization of crystalline granules in the MT lumen, replacing these structures with amorphous material (Figure 1I). Altogether, these results suggest that CLEs maintains MTs homeostasis, which is essential for tick blood processing and post-engorgement development.

### CLEs Maintain the Guanine–Adenine Purine Balance Required for Excretory Function

To determine the chemical composition of the crystalline granules within functional MTs, we analyzed MTs from control and TET-treated nymphs 4 days post-injection using Raman spectroscopy and polarized light microscopy^24,25^. Raman spectroscopic analysis revealed well-defined crystalline structures in the control group, in contrast, crystals in the TET-treated group were significantly smaller and less abundant (Figure 2A). The spectral profiles of the reddish crystals exhibited a characteristic Raman shift at 650 nm, overlapping with the reference spectrum for guanine and identifying it as the primary component (Figure 2B). Peak intensities were consistently higher in the control group than in the TET-treated group (Figure 2C), reflecting a greater guanine density per particle. To obtain a global metabolic profile of tick MTs, we compared the metabolite profiles of control and TET-treated nymphs using untargeted metabolomics. CLEs depletion induced dramatic alterations in lipid, pyrimidine, purine, and glucose metabolism (Figure 2D). Notably, we observed a significant reduction in the levels of guanosine, guanine and xanthine, accompanied by an increase in adenine and adenosine levels following CLEs depletion (Figures 2D, 2E and Table S1), indicating a metabolic shift in purine synthesis away from guanine and toward adenine.

**Figure 2.**
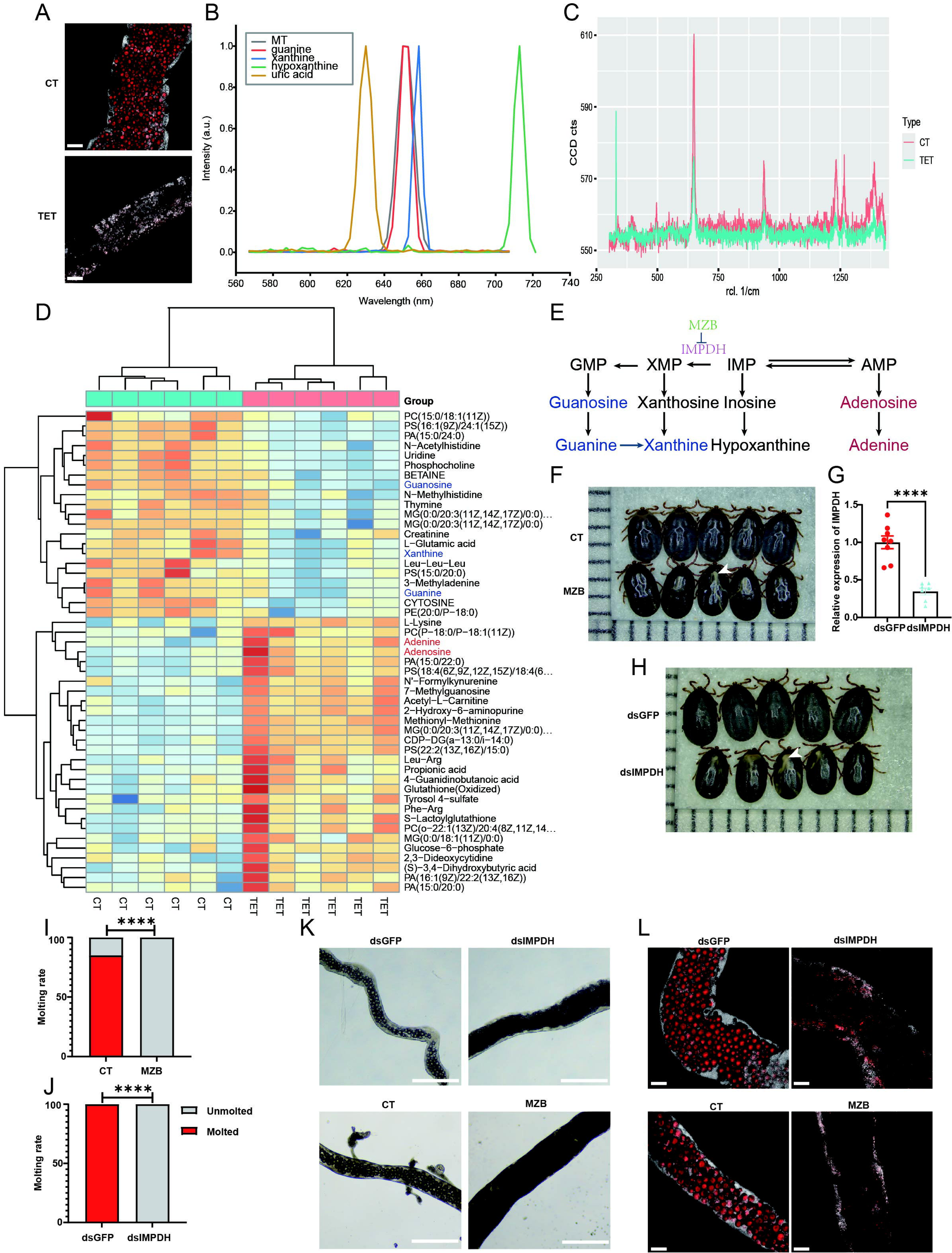
CLEs depletion skews purine metabolism in engorged nymphs. (A) Raman spectroscopy and polarized-light microscopy images of the MTs from the 0.9% NaCl (CT)- and TET-treated ticks 4 days post treatment. Scale bar, 20 μm. (B and C) Raman spectra of the luminal contents of MTs from the 0.9% NaCl (CT) and TET-treated ticks 4 days post-treatment. (D) Untargeted metabolomic profiling of MTs in CT and TET nymphs. (E) Schematic representation of adenine- and guanine-biosynthetic pathways. IMPDH, inosine 5′-monophosphate dehydrogenase. MZB, mizoribine. AMP, adenosine monophosphate. IMP, inosine monophosphate. XMP, xanthosine monophosphate. GMP, guanosine monophosphate. (F) Morphology of ticks treated with MZB or the 0.9% NaCl (CT) at 7 days after TET treatment. Arrow heads indicate dilated MTs. (G) *IMPDH* knockdown efficiency. Each dot represents one tick. Data are presented as mean ± SEM (n = 7-8). (H) Morphology of dsIMPDH- and dsGFP treated ticks 7 days after engorgement. Arrow heads indicate abnormal dilated MTs. (I and J) Molting rates of ticks treated with inhibitor (I) or dsRNA (J) at 14 days post-treatment. (K) Bright-field microscopy images of MTs collected 4 days after dsRNA or inhibitor treatment. Scale bar, 500 μm. (L) Raman spectroscopy and polarized-light microscopy images of MTs collected 4 days after dsRNA or inhibitor treatment. Scale bar, 20 μm. Statistical significance was assessed by student *t*-test in G, Fisher’s exact test in I and J. * p < 0.05, **** p < 0.0001.

Having established that symbiont loss shunts purine flux away from guanine, the principal nitrogenous excretory product in ticks^26^, we investigated whether suppressing guanine biogenesis is sufficient to trigger renal collapse and developmental failure. To this end, we inhibited inosine monophosphate dehydrogenase (*IMPDH*), the rate-limiting enzyme governing de novo guanine synthesis, via the small-molecule inhibitor mizoribine (MZB) or RNAi knockdown (Figures 2F to H). Pharmacological inhibition or knockdown of *IMPDH* fully phenocopied CLEs clearance, causing severe MTs dilation (Figures 2F to H), complete molting failure (Figures 2I and 2J), and loss of luminal guanine crystals (Figures 2K and 2L). Together, these results demonstrate that CLEs support host de novo guanine biosynthesis to maintain renal purine balance, establishing guanine production as an essential prerequisite for MTs function and post-engorgement development.

### CLEs Are Essential for Guanine-Mediated Nitrogen Excretion

Having shown that symbiont loss depletes luminal guanine crystals within the MTs, we hypothesized that this renal defect might compromise tick waste excretion. Unexpectedly, TET-treated engorged nymphs exhibited apparent hyper-defecation, generating a significantly higher total fecal mass than saline-injected controls (Figure 3A). While Raman microspectroscopy confirmed crystalline guanine as the principal constituent of control feces (Figure 3B), targeted metabolomic profiling revealed that both guanine and its catabolite, xanthine, were significantly reduced upon CLEs ablation (Figures 3C and 3D). Thus, despite increased fecal output, CLEs-depleted ticks exhibited impaired excretion of purine-based nitrogenous waste.

**Figure 3.**
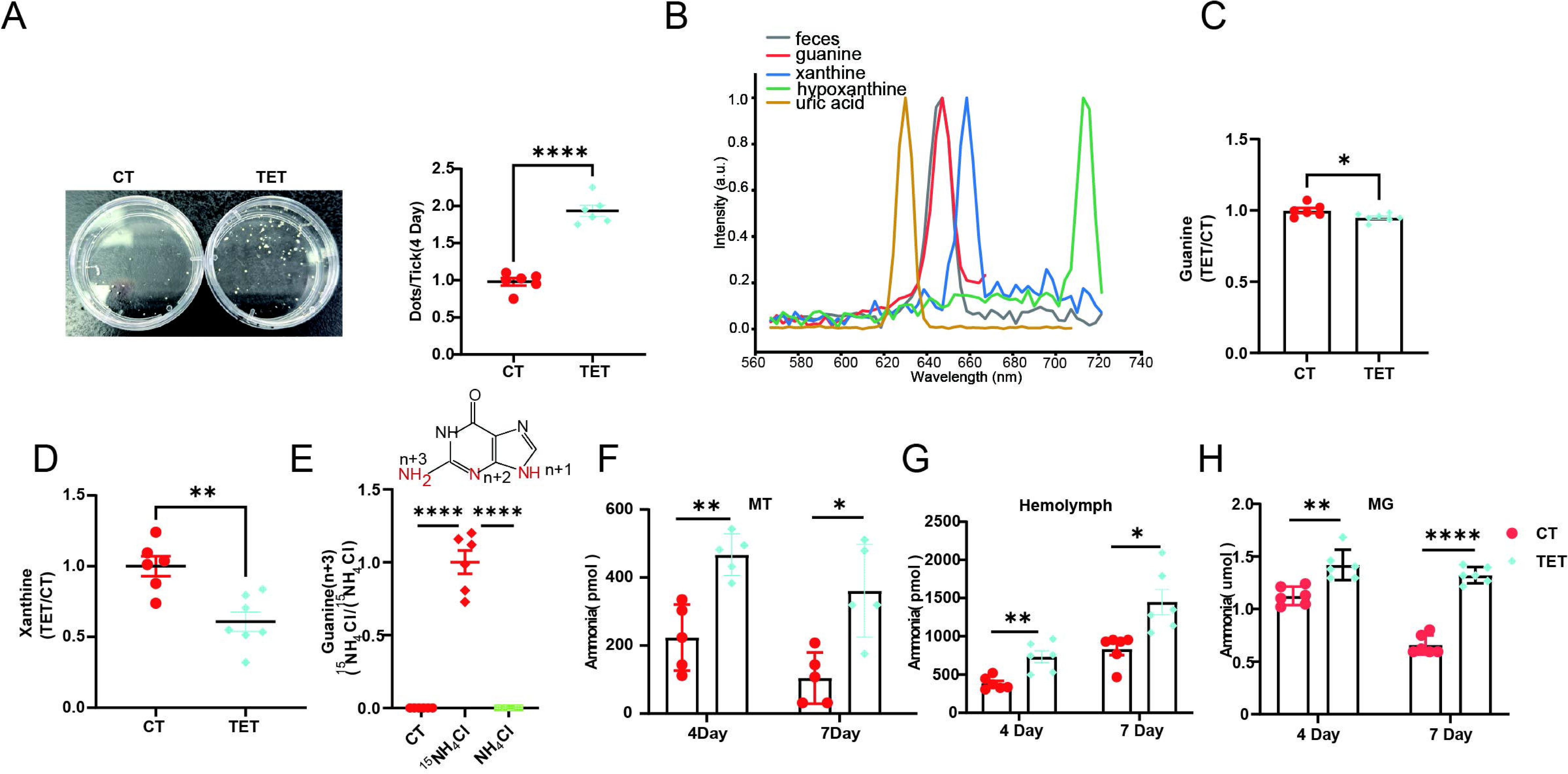
CLEs depletion affects tick defecation. (A) Representative fecal samples (left) and quantification analysis (right) collected from the 0.9% NaCl (CT)- and TET-treated groups 4 days post treatment. (B) Raman spectra of feces from TET- and CT-ticks 4 days post treatment. (C and D) Targeted metabolomic quantification of guanine (C) and xanthine (D) in tick feces following CLEs depletion. Each dot represents one pooled sample of fecal from 20 ticks. Data are presented as mean ± SEM (n = 6∼7). (E) The fold change of ^15^N-labelled guanine in fecal samples collected from the 0.9% NaCl (CT)-, ^15^N-labelled ammonium chloride (^15^NH_4_Cl) and ammonium chloride (NH_4_Cl)-treated groups 4 days post treatment. Red: N from glutamine. Each dot represents one pooled sample of fecal from 20 ticks. Data are presented as mean ± SEM (n = 6). (F, G, H) Ammonia levels in the MTs (F), hemolymph (G), and MG (H) at 4 and 7 days post treatment. Each dot represents one pooled sample of tissues from 10 ticks in f and g, or 3 ticks in h. Data are presented as mean ± SEM (F, n = 5, G and H, n = 6). Statistical significance was assessed by student *t*-test in C, D, F, G and H, and by one-way ANOVA in E.* p < 0.05, ** p < 0.01, **** p < 0.0001.

To trace the metabolic fate of the nitrogen derived from blood digestion, we performed in vivo isotope-tracing experiments using ¹⁵N-labeled ammonium chloride (¹⁵NH₄Cl). The administered ¹⁵N was rapidly incorporated into excreted guanine, with labeling detected at up to three nitrogen positions (Figure 3E), demonstrating that ammonia-derived nitrogen contributes directly to guanine biosynthesis and subsequent excretion. Notably, the breakdown of this guanine synthesis pathway in CLEs-depleted ticks led to severe nitrogen retention, accompanied by significantly elevated ammonia concentrations in the MTs, hemolymph and MG (Figures 3F to H).

To test whether systemic ammonia toxicity directly drives developmental failure, we microinjected engorged nymphs with ammonium chloride (NH₄Cl). Exogenous ammonia overload markedly delayed post-engorgement development and prevented normal ecdysis by day 14 (Figures S2A and S2B). Nevertheless, the treated ticks eventually completed ecdysis by 21 day (Figures S2C and S2D), presumably via CLEs-mediated detoxification. Together, these findings establish that CLEs support guanine-mediated nitrogen excretion, preventing nitrogenous waste accumulation and facilitating normal post-engorgement development.

### CLEs-derived folate supports guanine biosynthesis

De novo purine ring assembly requires glutamine as a nitrogen donor and folate-derived 10-formyltetrahydrofolate as a one-carbon donor (Figure 4A) ^27,28^. A primary metabolic function of CLEs endosymbionts is to supply B-vitamins such as folate, which is deficient in vertebrate blood meals^17,29^. To investigate whether impaired guanine synthesis results from folate deficiency, we measured folate levels in MTs via immunofluorescence staining using a folate-specific antibody. As expected, CLEs depletion significantly reduced folate fluorescence in the MTs of engorged nymphs (Figure 4B). LC-MS analysis confirmed that folate levels were markedly reduced following CLEs clearance (Figure 4C). To verify that CLEs-derived folate directly fuels tick folate pools, we inhibited bacterial folate synthesis by treating repleted ticks with glyphosate, an inhibitor of 5-enolpyruvylshikimate-3-phosphate synthase (EPSPS) in the shikimate/folate pathway (Figure 4A)^30^. Glyphosate treatment significantly reduced MTs folate levels, whereas exogenous supplementation with para-aminobenzoic acid (pABA), a downstream product of EPSPS, restored folate levels to control values as verified by both immunostaining and LC–MS (Figures S3A and S3B).

**Figure 4.**
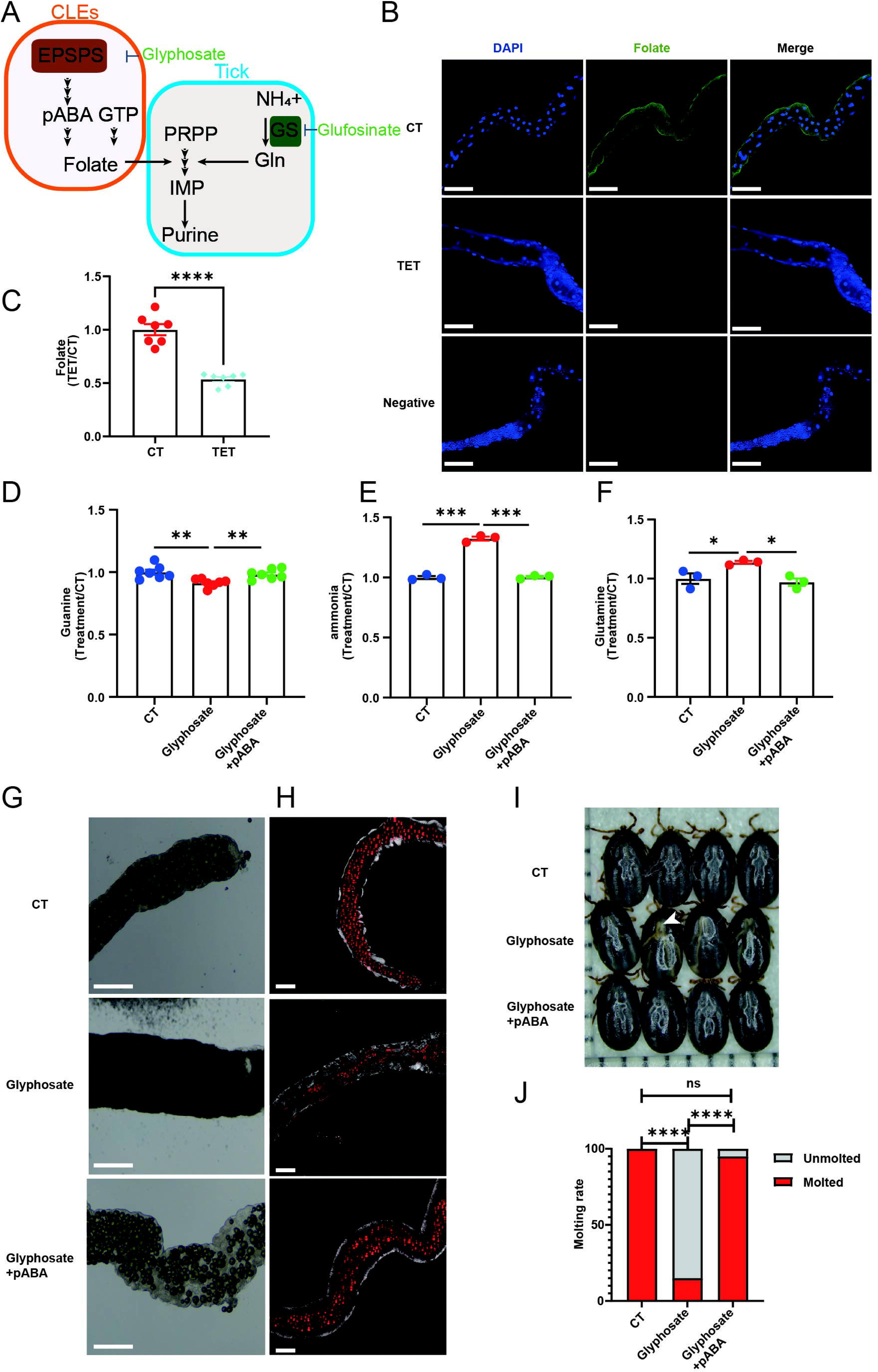
CLEs sustain host nitrogen homeostasis through folate-driven guanine biosynthesis. (A) Schematic representation of purine biosynthesis. EPSPS, 5-enolpyruvylshikimate-3-phosphate synthase. pABA, para-aminobenzoic acid. GTP, guanosine triphosphate. PRPP, 5-phosphoribosyl-1-pyrophosphate. IMP, inosine monophosphate. GS, glutamine synthetase. (B) Folate levels in the MTs of nymphs 4 days post 0.9% NaCl (CT) and TET treatment. Negative control (Negative), secondary antibody only. Scale bar, 100 μm. (C) Changes in folate levels in nymphs at 4 days post-treatment with 0.9% NaCl (CT) or TET quantified by LC-MS. Each dot represents one pooled sample of 20 ticks. Data are presented as mean ± SEM (n = 7). (D, E and F) Changes in guanine (D), ammonia (E) and glutamine (F) levels in nymphs at 4 days post-treatment with 0.9% NaCl (CT), glyphosate, and glyphosate supplemented with pABA by LC–MS. Each dot represents one pooled sample from 10 ticks in d, or 3 ticks in e and f. Data are presented as mean ± SEM (D, n = 7. E and F n=3). (G and H) Bright-field microscopy (G) and Raman spectroscopy and polarized-light microscopy images (H) of MTs at 4 days post-treatment. Scale bar, 100 μm in g, 50 μm in h. (I and J) Developmental phenotypes (I) and molting rates (J) at 14 days post-treatment. Arrow heads indicate abnormal dilated MTs. Statistical significance was assessed by student *t*-test in C, by one-way ANOVA in D, E and F, and by Fisher’s exact test in J. * p < 0.05, ** p < 0.01, *** p < 0.001, **** p < 0.0001; ns, not significant.

We next investigated whether CLEs-derived folate is required for host guanine biosynthesis. As expected, glyphosate-mediated inhibition of folate synthesis significantly decreased guanine abundance (Figure 4D), while driving a reciprocal accumulation of ammonia and glutamine. The supplementation of pABA restored both metabolites to physiological levels (Figures 4D to F). Raman spectroscopy and histological profiling further demonstrated that glyphosate exposure caused loss of crystalline guanine granules, severe MTs dilation, and complete ecdysis failure, fully recapitulating the TET phenotype, all of which were rescued by pABA supplementation (Figures 4G to J). Together, these findings demonstrate that CLEs drive host guanine biosynthesis by supplying essential folate, thereby promoting nitrogenous waste clearance and metabolic homeostasis during blood digestion.

### Impaired Ammonia Metabolism Induces Cellular damage in MTs and MG

Having established that symbiont depletion triggers nitrogen accumulation, we next examined whether this systemic hyperammonemia provokes cellular and tissue pathology. Because elevated ammonia directly stimulates the generation of reactive oxygen species (ROS) ^31^, we first evaluated ROS levels in the MTs using the superoxide-sensitive probe dihydroethidium (DHE). MTs from TET-treated engorged nymphs exhibited a marked increase in superoxide production relative to controls (Figure 5A). Because ammonia freely traverses cell membranes ^1,32,33^, and circulates throughout the hemolymph to the MG (Figures 3G and 3H), we next evaluated whether impaired renal clearance triggers collateral oxidative stress in the digestive tract. Indeed, DHE staining confirmed elevated ROS levels in the MG of symbiont-depleted nymphs (Figure 5A), which was direct phenocopied by microinjecting naive nymphs with exogenous ammonium chloride (NH₄Cl) (Figure S4A). ROS-mediated oxidation of guanine bases generates 8-hydroxy-2′-deoxyguanosine (8-OHdG), a canonical biomarker of genomic DNA damage^34^. Consistent with elevated oxidative stress, both CLEs clearance and direct ammonia overload induced profound 8-OHdG immunoreactivity in MTs and MG epithelial cells (Figures 5B and S4B). Additionally, strong fluorescent signals were detected within the MTs lumen, reflecting the high abundance of luminal guanine granules. Ultimately, this severe oxidative stress and DNA damage significantly suppressed cell proliferation in both the MTs and MG (Figures 5C and S4C). Together, these data establish that systemic ammonia accumulation causes systemic oxidative and genotoxic damage across tick renal and digestive tissues.

**Figure 5.**
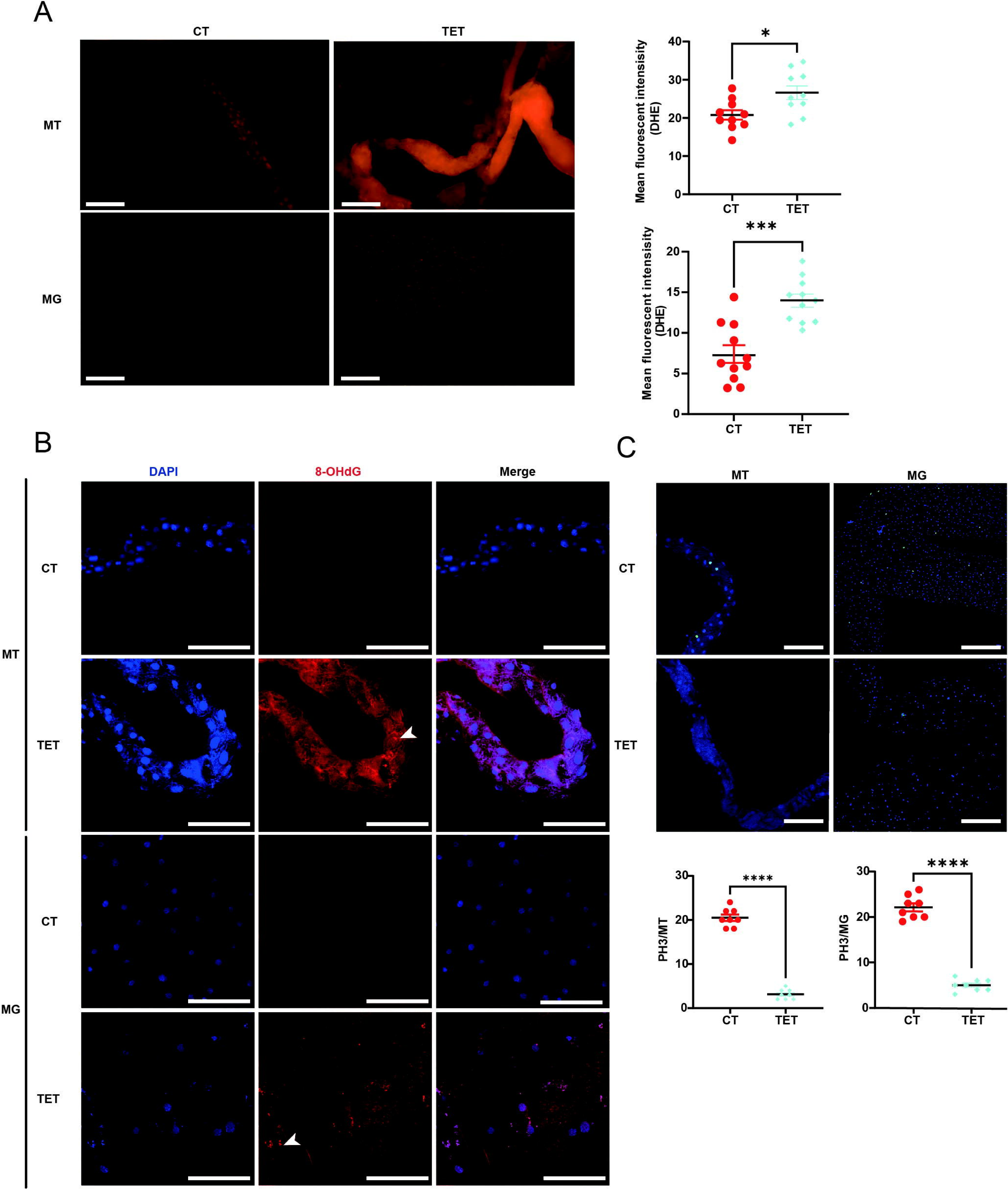
CLEs depletion triggers ROS accumulation, DNA damage and cellular proliferation arrest. (A) DHE (red) staining of ROS in the MTs and MG of ticks at 4 days post-treatment following administration of 0.9% NaCl (CT) or TET. Representative images are shown on the left. Quantification of mean fluorescence intensity is shown on the right. Each data point represents an individual MTs or MG. Data are pooled from two independent experiments and presented as mean ± SEM (*n* = 11). Scale bar, 100 μm. (B) Detection of DNA damage (red) in the MTs and MG after treatment. Nuclei were stained with DAPI (blue). Arrows head indicate DNA damage-positive regions. Scale bar, 100 μm. (C) PH3 immunostaining of proliferating cells (green) in the MTs and MG 4 days post-treatment (top), with corresponding quantification of pH3-positive cells (bottom). Nuclei were stained with DAPI (blue). Each dot represented an individual tick MT or MG. Data are presented as mean ± SEM (*n* = 6). Scale bar, 100 μm. Statistical significance was assessed by student *t*-test in A and C. *** p < 0.001, **** p < 0.0001.

### CLEs depletion impairs MG blood-meal digestion

Given the severe oxidative and genotoxic damage observed in the MG, we asked whether symbiont loss functional impairs blood-meal processing. Quantification of residual intra-gut contents revealed substantial hemoglobin accumulation in TET-treated nymphs relative to controls (Figure 6A), indicating an arrest in hemoglobin catabolism. Transcriptomic profiling of MG tissues uncovered broad transcriptional dysregulation following CLEs depletion with 3,057 upregulated and 3,405 downregulated genes. Notably, 14 genes encoding digestive enzymes were differentially expressed, with prominent alterations among members of the cathepsin family (Figures 6B, S5, and Table S2), pointing to a marked disruption of proteolytic capacity. Ticks process blood meals via a specialized endolysosomal proteolytic cascade wherein aspartic endopeptidases (Cathepsin D) initiate primary hemoglobin cleavage into ∼7–10 kDa intermediates, followed by secondary cysteine endo- and exopeptidase cleavage (Cathepsin B) into ∼4–6 kDa fragments and oligopeptides^35^. Enzymatic activity assays demonstrated marked suppression of both Cathepsin D and Cathepsin B activity in TET-treated MG (Figures 6C and 6D). Intriguingly, Cathepsin D activity was suppressed despite an increase in its transcript abundance. Because intracellular blood-meal digestion in ticks relies on the endolysosomal proteolytic system, we further investigated whether CLEs depletion perturbs autophagy-related processes in the MG. CLE depletion caused a significant decrease in the LC3-II/LC3-I ratio (Figure 6E), indicating suppressed autophagic activity. Together, these findings suggest that defective ammonia detoxification disrupts MG redox balance, autophagic homeostasis, and endolysosomal proteolysis, ultimately halting blood-meal digestion.

**Figure 6.**
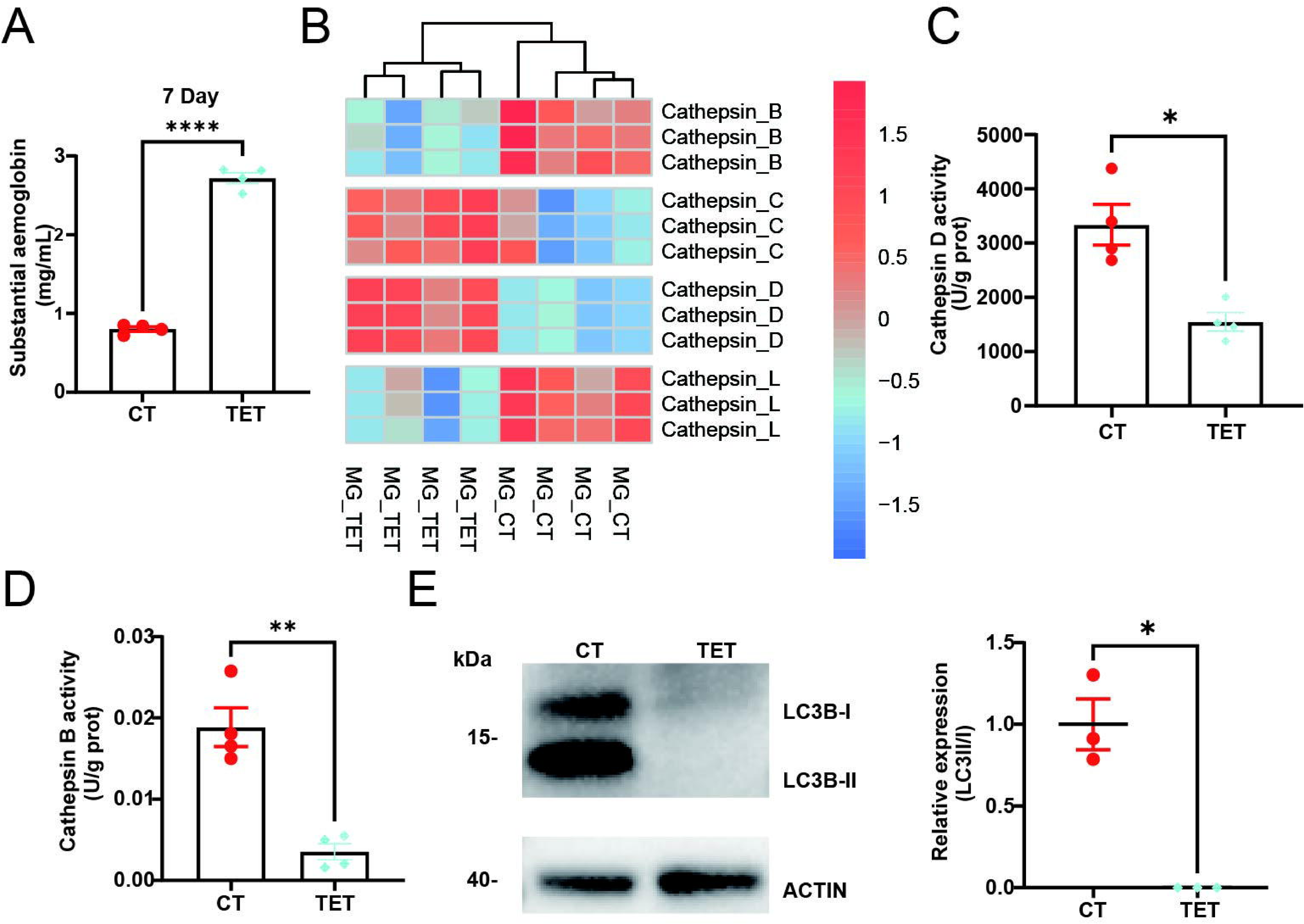
CLEs depletion impairs midgut proteolysis and blood digestion in engorged ticks. (A) Hemoglobin levels in the MG of ticks at 4 days post-treatment following administration of 0.9% NaCl (CT) or TET. Each dot represents one biological replicate comprising three pooled MG. Data are presented as mean ± SEM (n = 4). (B) Heating map of major digestive protease genes in the MG 4 days post-CLE depletion. (C and D) Enzymatic activities of cathepsin D (C) and cathepsin B (D) in the MG 4 days post-CLEs depletion. Each dot represents one biological replicate comprising three pooled MG. Data are presented as mean ± SEM (n = 4). (E) Western blot (left) and quantification analysis (right) of LC3B in CT/TET-treated nymphs. Statistical significance was assessed by student t-test in A, C, D and E. * p < 0.05, ** p < 0.01, **** p < 0.0001.

### Targeting Ammonia Metabolism for Tick Control

Because the accumulation of toxic ammonia waste compromises tick blood digestion and development, we next examined the potential of targeting this metabolic pathway for vector control. In ticks, glutamine synthetase (GS) catalyzes the primary assimilation of ammonia by converting glutamate and free ammonia into glutamine, an essential nitrogen donor for downstream guanine biosynthesis and waste excretion ^36^. Following CLEs depletion, GS activity was significantly reduced (Figure 7A). Tissue-specific expression analysis showed that *GS* was predominantly expressed in the MTs (Figure S6A). To verify the physiological requirement for GS in *H. longicornis*, we reduced GS activity through knocking down *GS* (Figure 7B). *GS* knockdown significantly reduced glutamine levels, while elevating free ammonia and glutamate levels (Figures 7C and 7D). Mirroring the phenotype of TET-treated ticks, *GS*-knockdown nymphs failed to molt to the adult stage and subsequently died (Figure 7E), establishing GS as a promising target for tick control.

**Figure 7.**
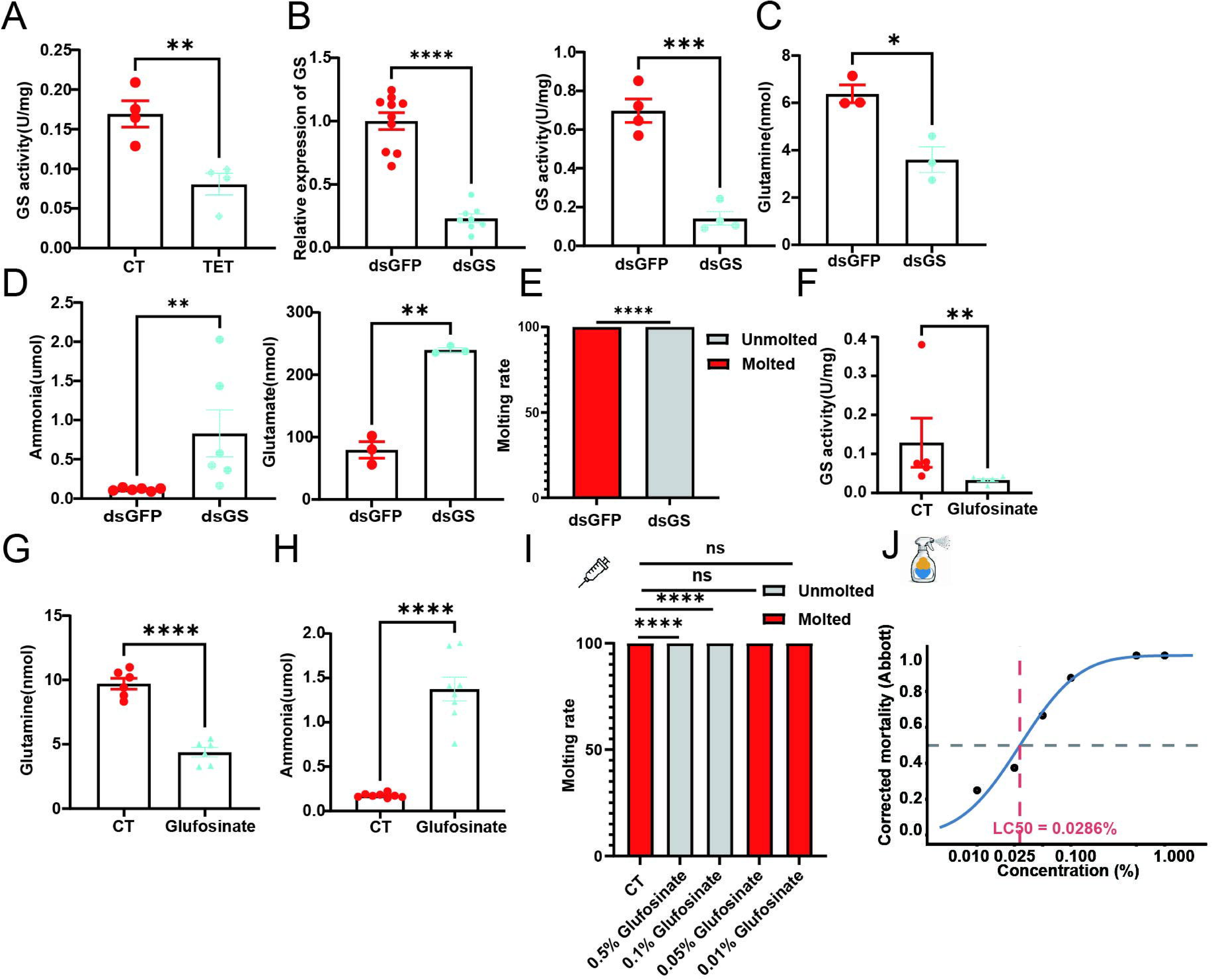
Targeting glutamine synthetase for tick control. (A) Changes in GS activity in ticks 4 days post CLEs depletion. Each dot represents one pooled sample of 3 ticks. (B) *GS* knockdown efficiency following dsRNA injection(right) and effects of *GS* knockdown on GS enzymatic activity (left). Each dot represents one tick. Data are presented as mean ± SEM (n =4 -10). (C and D) Effects of *GS* knockdown on glutamine (C), ammonia (D, left), and glutamate levels (D, right). Each dot represents one pooled sample from 3 ticks. Data are presented as mean ± SEM (n = 3-6). (E) Molting rates of ticks after *GS* knockdown. (F, G and H) Changes in GS activity (F), glutamine levels (G), and ammonia levels (H) in ticks 4 days after glufosinate injection. Each dot represents one pooled sample from 3 ticks. Data are presented as mean ± SEM (n = 5-8). (I) Effects of glufosinate injection on tick molting rates. (J) Concentration-dependent mortality of ticks following exposure to L-glufosinate spray. Statistical significance was assessed by student *t*-test in A-D, F-H. Fisher’s exact test in E and I.* p < 0.05, ** p < 0.01, *** p < 0.001, **** p < 0.0001. ns, not significant.

Building on these results, we next evaluated whether glufosinate, a widely used herbicide that inhibits plant GS^37^, could disrupt tick development and survival. Intrathoracically injection of 150 nL of increasing concentrations of glufosinate revealed that a 0.1% (w/v) glufosinate solution, a concentration corresponding to standard herbicidal application, significantly reduced tick GS activity (Figure 7F), decreased glutamine production (Figure 7G), elevated systemic ammonia levels (Figure 7H), ultimately leading to molting failure and mortality (Figure 7I). Because L-glufosinate is the biologically active enantiomer responsible for the herbicidal activity of the racemic mixture, it achieves comparable efficacy at lower concentrations, we next tested the effect of L-glufosinate on tick viability. Injecting 0.05% (w/v) L-glufosinate similarly inhibited tick growth and development (Figure S6B). To evaluate the practical potential of L-glufosinate as an acaricide, we simulated standard topical application by spraying L-glufosinate onto ticks and calculated the median lethal concentration (LC₅₀). The LC₅₀ of topically applied L-glufosinate was 0.0286% (w/v) (Figure 7J). Together, these results demonstrate that L-glufosinate exhibits potent acaricidal activity, confirming that GS-mediated ammonia metabolism represents an attractive target for tick control.

## Discussion

As the functional counterparts of the mammalian kidney, arthropod MTs act as the principal organs governing osmoregulation and nitrogenous waste clearance^1^. Although MTs frequently harbor specialized microbial communities, how resident endosymbionts shape renal physiology and systemic host homeostasis has remained unresolved. Using the parthenogenetic hard tick *H. longicornis*, we uncover a vital mutualistic mechanism wherein CLEs supply essential folate to support host de novo purine biosynthesis, enabling the conversion and detoxification of metabolic ammonia into excretory guanine (Fig. 8). Capitalizing on this host–symbiont metabolic dependency, we targeted host GS, a key enzyme in early ammonia assimilation, and identified the commercial herbicide glufosinate as a potent GS-target acaricide.

**Figure 8.**
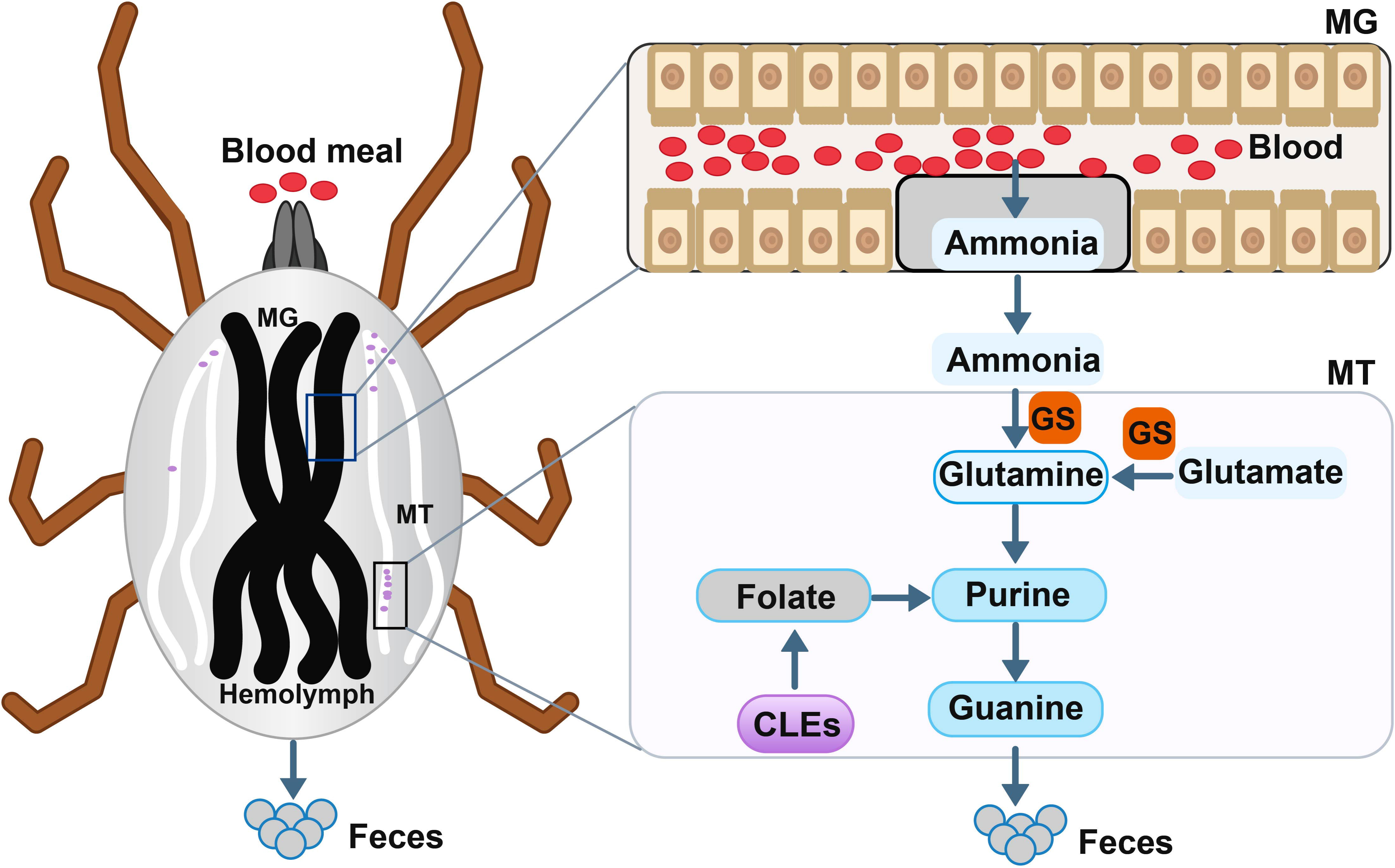
CLEs-derived folate supports guanine biosynthesis and nitrogen waste excretion in ticks.

As obligate blood feeders, ticks rely heavily on mutualistic endosymbionts to supplement nutritional deficiencies in blood meals and sustain physiological fitness^23,38,39^. We previously established that CLEs clearance in unfed *H. longicornis* suppresses blood intake by inhibiting the synthesis of serotonin that stimulates feeding behavior^23^. Here, we show that CLEs depletion post-engorgement blocks blood-meal digestion and arrests nymphal development, aligning with phenotypes observed upon symbiont loss in *Rhipicephalus microplus* and *R. sanguineus*^20,40^. Crucially, CLEs clearance induced severe MTs hypertrophy and loss of luminal crystalline structure, whereas clearing non-essential members of the microbiome left renal morphology intact. Given that MTs serve as the primary symbiotic niche for CLEs in nymphal ticks, these findings demonstrate that CLEs are specifically required to preserve renal homeostasis and excretory capacity.

Blood-meal digestion generates substantial nitrogen loads that threaten host cellular homeostasis. In blood feeding insects, they convert nitrogenous waste into relatively insoluble uric acid^41^. In ticks, both our and others’ studies show that guanine is a main nitrogenous waste product in tick feces^42,43^. However, direct biochemical evidence showing that free ammonia is metabolically funneled into guanine has remained lacking. Using stable isotope tracing, we show that the free ammonia is incorporated into up to three nitrogen positions of excreted guanine, verifying that de novo guanine biosynthesis serves as the primary route for ammonia elimination. Because guanine is poorly soluble, its precipitation as luminal crystalline granules enables ticks to clear massive nitrogen burdens while conserving water, a critical adaptation for terrestrial hematophagy^42^.

Although the canonical role of CLEs is to provision B vitamins deficient in vertebrate blood^17^, whether and how these symbiont-derived cofactors regulate specific host physiological processes has remained largely unresolved. Here, we show that CLEs-derived folate is indispensable for fueling host *de novo* guanine biosynthesis, coupling nutritional symbiosis directly to nitrogenous waste detoxification. Intriguingly, it remains to be fully elucidated why the suppression of guanine generation drives a reciprocal accumulation of adenine and adenosine. One possibility is that adenylate pools are buffered by multiple convergent metabolic inputs, including residual de novo synthesis, active adenine salvage pathways, and elevated catabolic turnover of nucleic acids during cellular stress, which collectively sustain or elevate adenine pools. Furthermore, MTs hypertrophy may result, in part, from metabolic shifts that alter purine solubility and physical dynamics within the renal lumen. Whereas guanine is exceptionally insoluble and forms luminal crystalline deposits, adenine is substantially more soluble^44^. However, because luminal water content and osmotic pressure were not directly measured, this hypothesis awaits future experimental validation.

In addition, co-deficiencies in other CLEs-supplied vitamins may further exacerbate renal dysfunction. For instance, because CLEs synthesize nicotinate/niacin (vitamin B3) ^21,29^, depletion of the tick NAD⁺ pool required for IMPDH activity may impose an additional enzymatic bottleneck on guanine production. Thus, while folate provides a direct mechanistic link to purine-dependent nitrogen clearance, the full metabolic impact of CLEs clearance likely reflects the compound loss of multiple symbiont-derived B vitamins.

Our findings also provide a rationale for why CLEs are concentrated in an excretory organ. Localizing microbial folate synthesis within MTs epithelial cells places cofactor supply directly at the primary site of purine assembly and nitrogenous waste precipitation. This spatial coupling is uniquely advantageous during post-engorgement digestion, when rapid blood-meal catabolism releases a massive influx of toxic nitrogen. Significantly, pathways for folate, riboflavin, and biotin biosynthesis have been repeatedly retained across independently evolved tick endosymbionts, including *Francisella*-like (FLE) and *Rickettsia*-like (RLE) lineages ^45–47^. Like CLEs, FLEs and RLEs display marked tropism for host MTs and reproductive organs^48–50^. The shared renal tropism and conserved physiological pathologies observed upon symbiont clearance strongly suggest that microbial support of nitrogen waste excretion represents an evolutionarily conserved mutualistic archetype across tick–endosymbiont clades.

In this study, we show that hyperammonemia drives marked accumulation of ROS and oxidative DNA damage, accompanied by suppressed cell proliferation across both the MTs and MG. This oxidative stress reshapes midgut gene expression profiles, and impairs epithelial regeneration, ultimately arresting blood-meal digestion. Beyond localized organ damage, elevated ammonia is known to alter circulating neurotransmitter levels, perturb intestinal neurotransmitter-receptor signaling, activate the PLC–Ca²⁺ axis, and induce endoplasmic reticulum stress^31^. Although downstream signaling cascades may vary across tissues and species, these findings demonstrate that renal excretory failure propagates inter-organ toxicity, triggering a systemic collapse of cellular processes required for post-engorgement development.

Given its central role in nitrogen clearance, targeting host ammonia assimilation addresses the critical need for acaricide targets with novel modes of action. GS, highly expressed in MTs, captures ammonia by incorporating it into glutamine^51^, simultaneously reducing free ammonia toxicity and generating the amide-nitrogen donors required for *de novo* purine assembly. RNAi-mediated knockdown of GS halts glutamine production, drives lethal hyperammonemia, and causes post-engorgement mortality. Pharmacological inhibition of GS with glufosinate and its active isomer L-glufosinate fully phenocopies this genetic knockdown, validating GS as an attractive target for acaricide design. In addition, as a canonical herbicidal, glufosinate might also have the potential to use as acaricidal. Nevertheless, if glufosinate was repurposed for environmental tick control, specific residue, livestock-exposure and non-target-organism assessments would be required to establish field safety guidelines. Concurrently, small molecules that target the supply of symbiont-derived folate offer an alternative strategy for tick control. Together, our findings extend the function of tick endosymbionts from micronutrients suppliers to waste eliminators that sustain host nitrogen clearance during hematophagy. The MTs microbiota is thus not simply resident within an excretory niche, but forms an integral component of tick renal and systemic metabolic physiology.

## Methods

### Ethics statement

All animal experiments were performed in accordance with the guidelines of the animal care and use of Fudan University and were approved by the Experimental Animal Welfare and Ethics Committee of Fudan University.

### Ticks

The parthenogenetic strain of *H. longicornis* used in this study was originally collected from Tengchong City, Yunnan Province, China, and maintained in the insectary at Fudan University. Ticks were maintained under controlled environmental conditions at 28°C and 85% relative humidity with a 12 h light/12 h dark photoperiod. Larvae, nymphs, and adults were allowed to feed on BALB/c mice. After engorgement and detachment from the host, ticks were maintained until molting or oviposition and subsequently progressed to the next developmental stage. Survival and molting were monitored daily. The number of fecal dots was counted on day 4 after treatment.

### Antibiotic treatment

A tetracycline stock solution (20 mg/mL) was prepared by dissolving tetracycline hydrochloride (Diamond, China) in sterile 0.9% NaCl. Engorged nymphal *H. longicornis* were microinjected intrathoracically with 150 nL tetracycline stock solution or 150 nL of an antibiotic solution containing 1,000 U/mL penicillin, 1 mg/mL streptomycin, and 1 mg/mL gentamicin (PSG; Sigma-Aldrich, USA) using a Nanoinject III microinjection system (Drummond Scientific Company, USA). Age-matched engorged nymphs injected with an equivalent volume (150 nL) of sterile 0.9% NaCl served as controls.

### Quantification of microbiota

Full engorged nymphal *H. longicornis* were collected four days after antibiotic treatment. MTs from 10 ticks were pooled as one biological sample. Total DNA was extracted using the Homes–Bonner method^52^. CLEs, *Streptomyces* sp., *Pseudomonas* sp. density in the MTs was quantified using genus-specific *16S rRNA* gene primers. Quantitative real-time PCR (qPCR) was performed using a Roche Light Cycler 96 Real-Time PCR Detection System with SYBR Green qPCR Master Mix (Thermo Fisher, China). The *H. longicornis actin* gene was used as the reference gene. The primer sequences are listed in Table S3.

### Fluorescent *in situ* hybridization

MTs from full engorged nymphs were dissected in PBS four days after antibiotic treatment. Sample preparation and FISH were performed as described previously^50^. Tissues were fixed in 4% paraformaldehyde for 1 day at 4°C. After fixation, samples were washed by 1× PBS 4 times for 20 min. Tissues were dehydrated in an ethanol series (70%, 95%, and 100%). MTs were subjected to hybridization with 10 ng/μl *Coxiella* sp.-specific probes^53^ at 45°C for 6 h. Finally, tissues were mounted with DAPI. Tissues were visualized using a Leica Stellaris confocal microscope. One focal plane was taken for each image.

### Metagenomic Analysis

Total DNA was extracted from MTs dissected from fully engorged nymphal ticks 4 days after repletion using the DNeasy® PowerSoil® Pro Kit according to the manufacturer’s instructions (QIAGEN, Germany). MTs from 20 ticks were pooled as one biological replicate, with four independent pools prepared in total. Metagenomic sequencing of DNA was performed on the Illumina HiSeq platform (Novogene, Beijing, China) with four biological replicates per group. After quality control, sequencing reads were aligned to the *H. longicornis* reference genome using Bowtie2 to remove host-derived sequences^54^. The remaining non-host reads were classified taxonomically using Kraken2 against the Kraken2 reference database^55^. Taxonomic abundances were summarized at the genus level, and bacterial community composition and relative abundance profiles were analyzed and visualized using ggplot2 R package^56^.

### Raman spectroscopy and polarized light microscopy

MTs or fecal samples were collected 4 days after treatment, mounted on glass slides and imaged by stimulated Raman scattering microscopy using an FV3000 laser-scanning microscope (Olympus, Germany) coupled to an Insight X3+ femtosecond optical parametric oscillator (Newport, USA). A 650-nm Stokes beam and a tunable 600–1,300-nm pump beam were used, with the Stokes beam modulated at 20 MHz. Images were acquired using a 25× water-immersion objective at 1,024 × 1,024 pixels, a pixel dwell time of ∼2 μs and a spatial resolution of ∼350 nm.

### Gene knockdown

Gene knockdown in ticks was performed as described^23^. In brief, double-stranded RNA (dsRNA) was synthesized using the MEGAscript T7 transcription kit (Thermo Fisher, USA) with primers listed in Supplementary Table 3. Nymphs were microinjected with 20 ng of dsRNA through the anal pore. The treated ticks were then allowed to recover for 1 day under standard rearing conditions. The ticks were then allowed to feed on mice until fully engorged and naturally detached from the host. The efficiency of *IMPDH* and *GS* knockdown was determined by RT-qPCR. The target genes and corresponding primer sequences were shown in Table S3.

### Inhibitor and nutrient administration

For anal pore microinjection, inhibitors or nutrients were introduced to nymphs one day after repletion. Mizoribine (ACMEC, China) at 0.75 μg per tick, NH₄Cl (Diamond, China) at 7.5 μg per tick, glyphosate (ACMEC, China, G97900) at 1.5 μg per tick, and 3 μg pABA (ACMEC, China) per tick were used. Glufosinate and L-glufosinate (ACMEC, China) were serially diluted to final concentrations of 0.5% (w/v), 0.1% (w/v), 0.05% (w/v) and 0.01% (w/v) for injection.

For Topical application, 10%(w/v) L-glufosinate formulation was diluted in sterile double-distilled water (ddH₂O) to final concentrations of 0.01%(w/v), 0.025%(w/v), 0.05%(w/v), 0.1%(w/v), 0.5%(w/v) and 1%(w/v), with a corresponding vehicle-treated group serving as the control. Ticks were placed in 10-cm Petri dishes lined with filter paper, and 2 mL of the corresponding L-glufosinate solution was evenly sprayed into each dish. Tick mortality was recorded daily until all ticks in the control group had completed molting.

### LC-MS analysis

For untargeted metabolomics, MTs were dissected from 200 fully engorged nymphs at 4 days after treatment and pooled to constitute one biological replicate. Untargeted metabolomic analysis was performed on an LC-40 UHPLC system (Shimadzu, Japan) coupled to a ZenoTOF 7600 mass spectrometer (Sciex, USA) with an electrospray ionization interface (ESI). Six were prepared per treatment group for LC–MS measurement. Metabolite extraction and LC–MS analysis were carried out at the State Key Laboratory of Genetics and Development of Complex Phenotypes, Fudan University. Raw LC–MS data were processed using SCIEX OS software (SCIEX, USA).

For targeted quantification of folic acid, guanine and xanthine, 10 fully engorged nymphs, or feces from 20 fully engorged nymphs were collected at 4 days after treatment and pooled to constitute one biological replicate. Targeted LC-MS/MS analysis was performed using an LC-40 ultra-high-performance liquid chromatography (UHPLC) system (Shimadzu, Japan) coupled to a SCIEX 7500+ QTRAP mass spectrometer (SCIEX, USA) equipped with an electrospray ionization (ESI) source. Data acquisition and processing were performed using SCIEX OS software (SCIEX, USA). Authentic reference standards of folic acid (Yuanye, China), guanine (BBI, China) and xanthine (BBI, China) were used for metabolite identification and quantification. Calibration curves were generated using serial dilutions of the corresponding reference standards. The concentrations of target metabolites were determined from their chromatographic peak areas using the respective calibration curves.

### Ammonia quantification

MTs or hemolymph collected from 10 ticks were pooled in 100 μL of the extraction buffer provided with the kit and homogenized using a disposable pestle. The homogenates were centrifuged at 8,000 × g for 10 min at 4 °C, and the supernatants were collected. Ammonia levels were measured according to the manufacturer’s instructions (mlbio, China).

MG or whole-ticks from three ticks were pooled in 500 μL of extraction buffer provided with the kit and homogenized using a disposable pestle. Ammonia levels were then measured according to the manufacturer’s instructions using a commercial blood ammonia assay kit (Solarbio, China), which was selected to minimize potential interference from residual host blood in the samples.

### Quantification of glutamine and glutamate

Three ticks were pooled in 500 μL of extraction buffer provided with the kit and homogenized using a disposable pestle. An equal volume (500 μL) of chloroform was then added, and the samples were vigorously mixed for 5 min. After centrifugation at 12,000 × *g* for 5 min at 4°C, the upper aqueous phase was collected for subsequent analysis. Glutamine and glutamate levels were quantified according to the manufacturers’ instructions using commercial assay kits for glutamine (Grace Biotechnology, China) and glutamate (Grace Biotechnology, China), respectively.

### Immunohistochemistry

For ticks, the MTs and MG from full engorged nymphs collected four days after treatment were dissected in PBS and fixed in a 1.5 mL Eppendorf tube containing 4% PFA for 1 h at RT. After washing with PBS, the midguts were permeabilized with PBS containing 0.1% Triton X-100 for 15 min and incubated with blocking buffer (Epizyme, China) for 1 h, and then incubated with primary antibodies overnight at 4 °C. Antibodies used in this study included mouse anti-folate (WATSON.BIO, China; 1:1,000), rabbit anti-Phospho-Histone H3 (S10) (HUABIO, China; 1:1,000) and rabbit anti-8-OHdG (DNA/RNA Damage) (MCE, USA; 1:1,000). After washing with Tris-buffered saline containing 0.1% Tween 20 (TBST) (Epizyme, China), the slides were incubated with secondary antibodies for 1 h. The secondary antibodies were Alexa Fluor 488-conjugated goat anti-mouse IgG (Thermo Fisher, USA), Alexa Fluor 488-conjugated goat anti-rabbit IgG (Thermo Fisher, USA), or Alexa Fluor 546-conjugated goat anti-rabbit IgG (Thermo Fishe, USA). The tissues were stained with 4’,6’-diamidino-2-phenylindole (DAPI) (Solarbio, China) and the slides were mounted on glass coverslips using mounting media (Sigma, USA). Images were acquired with using a Nikon positive laser scanning confocal microscope.

### ROS detection

MTs and MGs four days after treatment were dissected in PBS and stained with 5 μM of the intracellular ROS-sensitive dye Dihydroethidium (DHE, Beyotime, China) for 20 min at room temperature in dim light, followed by 3× washings in PBS for 15 min. Then the midguts were stained with DAPI for 10 min and mounted using Fluoromount Aqueous Mounting Medium (Sigma-Aldrich, USA). Images were acquired using a fluorescence microscope (Olympus, Germany). The same exposure parameters were used to compare fluorescence levels in different samples. Mean fluorescence intensity from the whole MG and MTs was measured and calculated by Image J.

### Transcriptome analysis

Four days after tetracycline treatment, the MG from full engorged *H. longicornis* nymphs were dissected and divided into four biological replicates with 20 ticks were pooled as one biological replicate. Total RNA was extracted using AG RNAex Pro Reagent according the manufacturer’s instructions (AG, China) and sent to Novogene (Beijing, China) for library construction and sequencing using Illumina HiSeq™. Clean reads were aligned to the reference genome using HISAT2, and gene-level read counts were obtained using featureCounts based on the reference gene annotation^57^. Differential expression analysis was performed using the DESeq R package^58^. Genes with an adjusted P-value < 0.05 and fold change > 2 were considered to be significantly differentially expressed genes.

### Hemoglobin quantification

The hemoglobin levels of ticks were measured using a hemoglobin assay kit (Abcam, USA) according to the manufacturer’s instructions. Three midguts four days after tetracycline treatment were pooled for one biological sample. Each sample was homogenized in 500 μL distilled water and used for hemoglobin quantification immediately.

### Western Blot

Six MGs from fully engorged ticks were pooled and homogenized in RIPA buffer containing protease (Epizyme, China). Lysates were then centrifuged at 16,000 g, 4 °C for 10 min to remove the pellet and the supernatant was collected. Western blot analyses were performed as previously described. The primary antibodies, anti-ACTIN (HUABIO, China; 1:5000) and anti-LC3B (HUABIO, China; 1:3000), and the secondary antibodies, goat anti-rabbit IgG HRP (HUABIO, China; 1:5000), were used in this experiment.

### Midgut digestive enzyme activity analysis

For enzymatic activity assays, midguts were dissected from three fully engorged *H. longicornis* nymphs per replicate and homogenized on ice. Homogenates were centrifuged at 10,000 × g for 10 min at 4 °C, and supernatants were collected. Protein concentration was quantified using an aliquot of each supernatant, while the remaining sample was stored on ice prior to analysis. Cathepsin B and cathepsin D enzymatic activities were quantified using Cathepsin B and Cathepsin D Activity Fluorometric Assay Kits (Elabscience, China), respectively, following the manufacturer’s instructions.

### Glutamine synthetase activity assay

Three ticks were pooled in 500 μL of extraction buffer provided with the kit and homogenized using a disposable pestle. The homogenates were centrifuged at 12,000 × *g* for 5 min at 4°C, and the supernatants were collected. Glutamine synthetase (GS) activity was measured according to the manufacturer’s instructions using a commercial GS activity assay kit (Solarbio, China). Enzyme activity was normalized to tick mass.

## Statistical analysis

All analyses were performed using GraphPad Prism 8.0 software. All experiments were performed at least twice independently. Statistical analyses were conducted as described in the corresponding figure legends.

## Data availability

Raw data from next-generation sequencing are available from the NCBI (BioProject: PRJNA1547915). LC–MS raw data are available from Zenodo (https://doi.org/10.5281/zenodo.20682763). All other data are available in the paper or its Supplementary Information.

## Supporting information

Table S1. Untargeted metabolomics of MTs from control (CT) and tetracycline-treated (TET) nymphs.

Table S2. Differentially expressed genes in MG of CLEs depleted ticks compared with the 0.9% NaCl -treated (CT) group.

Table S3. Primers used in this study.

## Acknowledgements

We thank Professor Zhexue Quan (Fudan University) and PhD Boyuan Yang (Fudan University) for aiding metagenomic analysis, Associate Researcher Yanpeng An for valuable assistance with metabolomic analysis. This study was supported by the Key Research and Development Program sponsored by The Ministry of Science and Technology (MOST) (2023YFA1801000 to J. W.) and National Natural Science Foundation of China (NSFC) Young Scientists Fund (A) (32525016 to J.W.). The funders had no role in study design, data collection and analysis, decision to publish, or preparation of the manuscript.

## Author contributions

W.Z. and J.W. conceived and designed the project. W.Z., C.L., J.W., Y.L., M.J., and R.Z. designed the experiments. W.Z., Y.L., C.L., and H.Z. performed the experiments. W.Z. and L.D. conducted the metagenomic and transcriptomic bioinformatics analyses. J.W. and M.J. acquired resources and supervised the study. W.Z. wrote the original draft. J.W. and M.J. reviewed and edited the manuscript.

---

**Figure S1.**
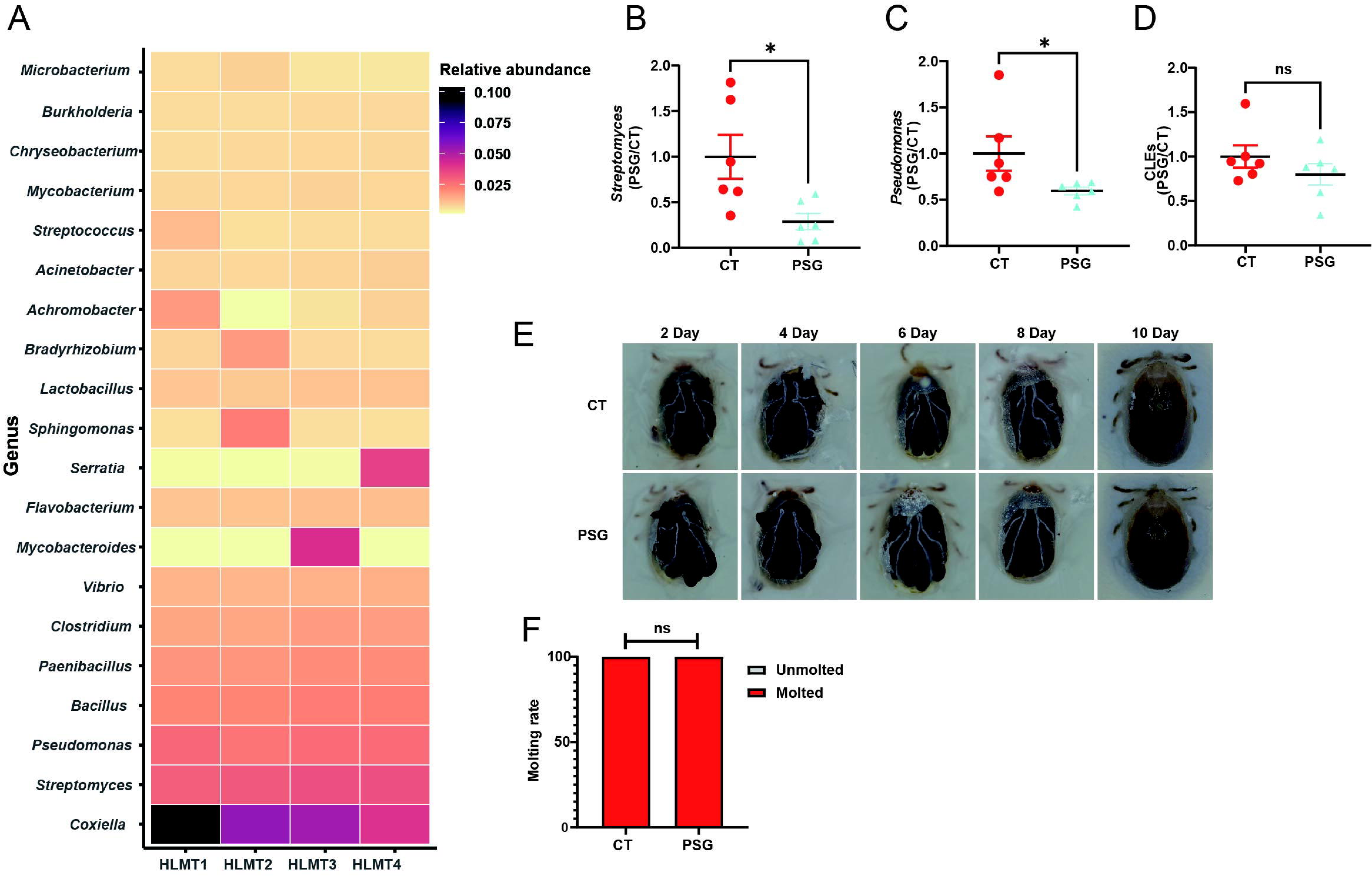
PSG treatment has no influence on tick post-feeding development. (A) Relative abundance of the top 20 bacterial genera in the MTs of engorged nymphal *H. longicornis*. (B, C and D) Fold change of *Streptomyce*s sp. (B), *Pseudomonas* sp. (C) and CLEs (D) in the 0.9% NaCl (CT)- and PSG-treated groups at 4 days post-injection. The abundance of *Streptomyces* sp. (B) and *Pseudomonas* sp. (C) and CLEs (D) in PSG group was normalized to that in controls. Each dot represents one pooled sample of MTs from 10 ticks. Data are presented as mean ± SEM (n = 6) (E) Morphology of MTs in Control (CT) and PSG-treated nymphs from 2 to 10 days post-treatment. (F) Molting rates of engorged control and PSG-treated nymphs at 14 days after treatment. Statistical significance was assessed by student *t*-test in B, C and D, Fisher’s exact test in F. * p < 0.05, ** p < 0.01; ns, not significant.

**Figure S2.**
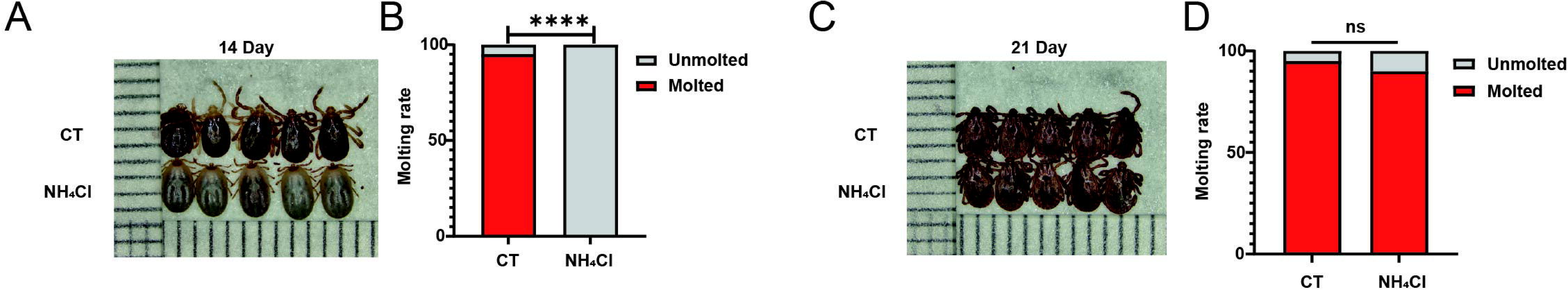
NH_4_Cl-treatment delays tick post feeding development. (A and B) Developmental phenotypes (A) and molting rates (B) of nymphs 14 days post 0.9% NaCl (CT)- and ammonium chloride (NH_4_Cl) treatments. (C and D) Developmental phenotypes (c) and molting rates (d) of nymphs 21 days post the 0.9% NaCl (CT)- and ammonium chloride (NH_4_Cl) treatment. Statistical significance was assessed by Fisher’s exact test in b and d. **** p < 0.0001; ns, not significant.

**Figure S3.**
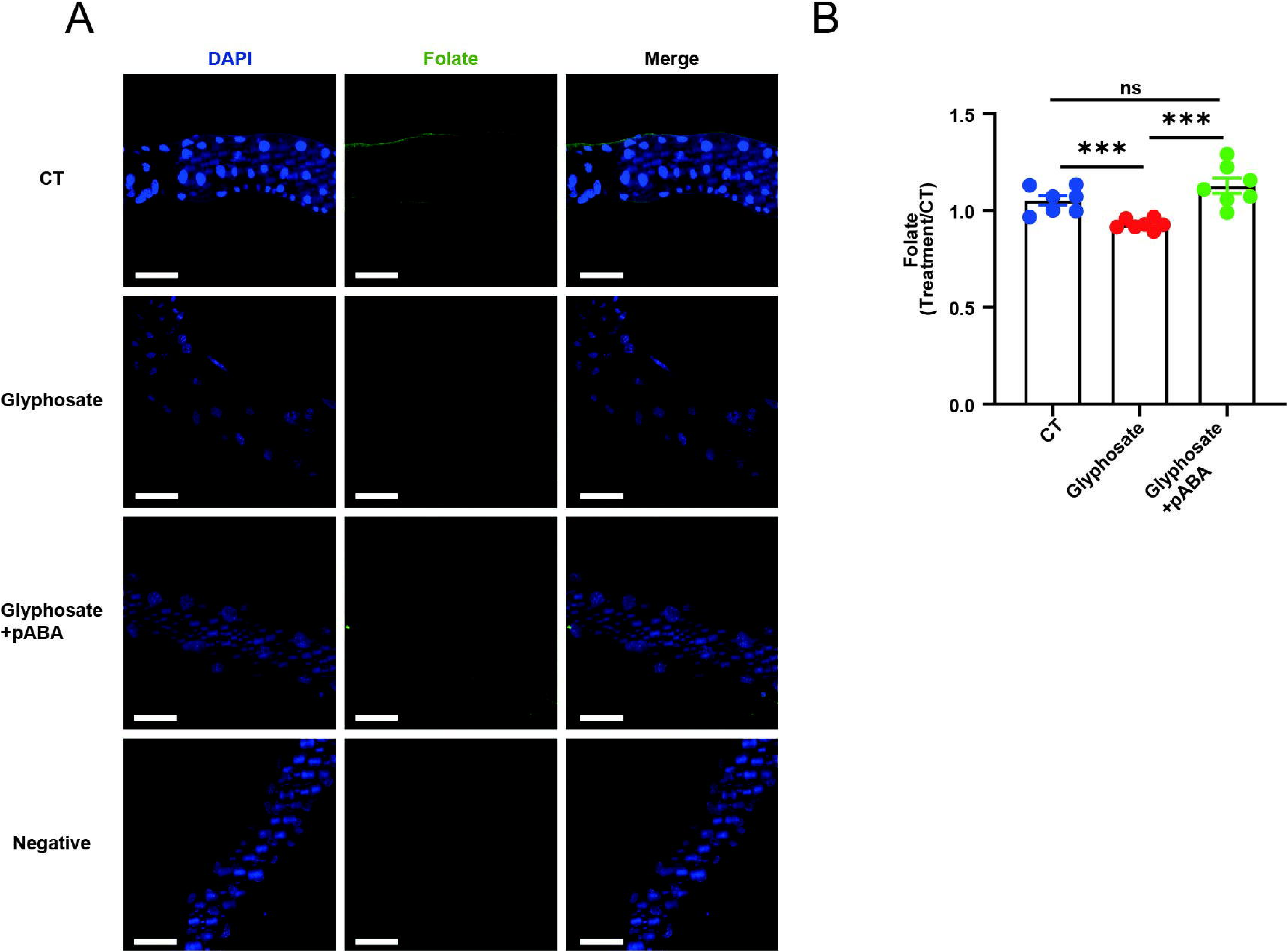
Glyphosate-mediated inhibition of EPSPS reduces folate biosynthesis. (A) Immunostaining of folate in tick MTs at 4 days post-treatment following administration of 0.9% NaCl (CT), glyphosate, or glyphosate supplemented with *p*ABA. Negative control (Negative), secondary antibody only. Scale bar, 100 μm. (B) LC–MS quantification of folate levels in nymphs at 4 days after treatment with 0.9% NaCl (CT), glyphosate, or glyphosate supplemented with *p*ABA. Each dot represents one pooled sample of 20 ticks. Data are presented as mean ± SEM (n = 7). Statistical significance was evaluated by one-way ANOVA in B. *** p < 0.001; ns, not significant.

**Figure S4.**
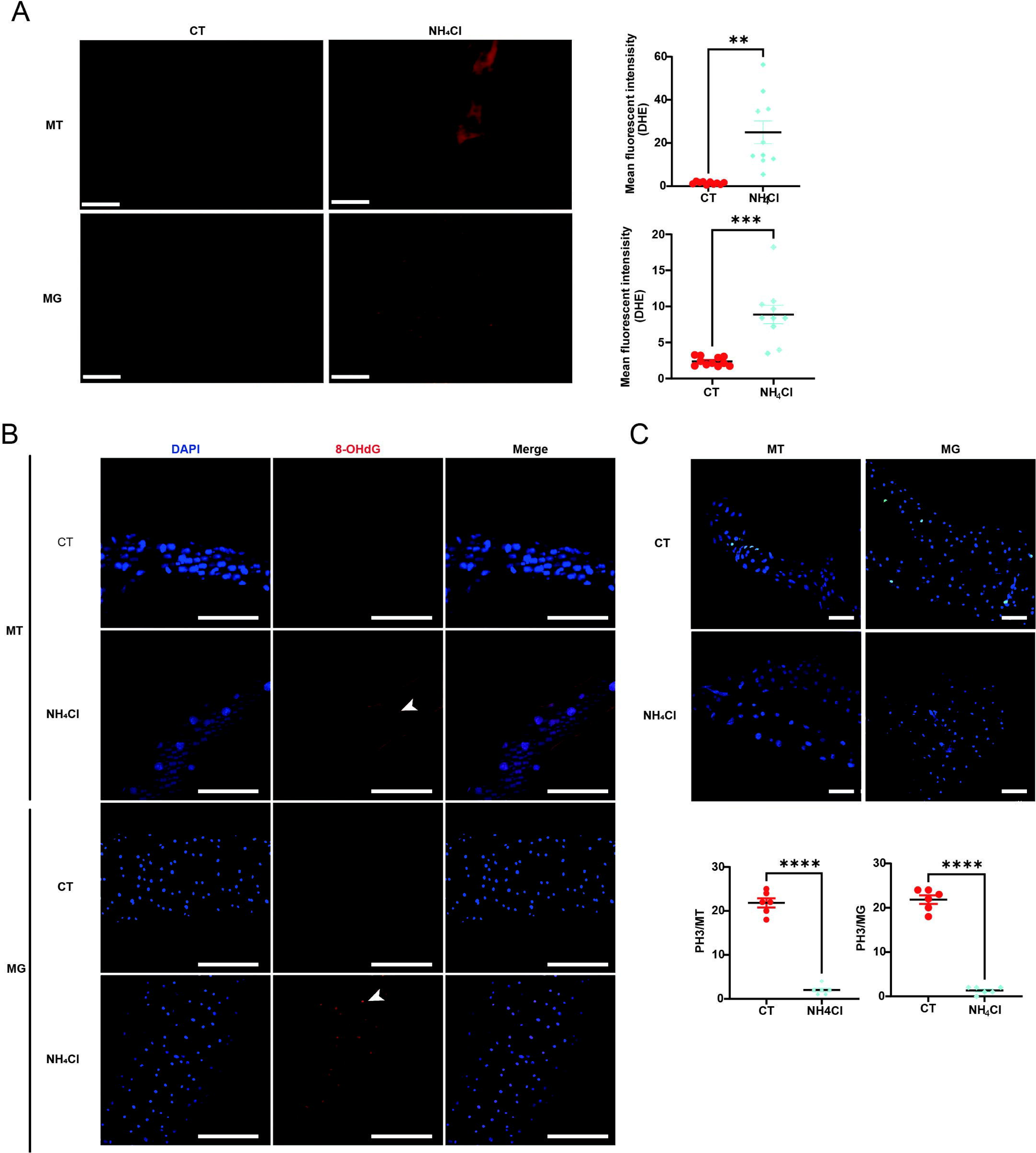
Ammonia overload triggers ROS accumulation, DNA damage and cellular proliferation arrest. (A) DHE (red) staining in the MTs and MG of ticks treated with 0.9% NaCl (CT) and ammonium chloride (NH_4_Cl) 4 day post-treatment. Representative images were shown (left). Mean fluorescent intensity was measured and calculated (right). Each dot represented an individual tick MT or MG. Data were pooled from two independent experiments and shown as mean ± SEM (n = 11). Scale bar, 100 μm. (B) Detection of DNA damage in the MTs and MG after ammonium chloride (NH_4_Cl) treatment. Arrows head indicate DNA damage-positive regions. Scale bar, 100 μm. (C) Stem cells in the MTs and MG after ammonium chloride (NH_4_Cl) treatment were visualized by PH3 staining (upper), with corresponding quantification(lower). Scale bar, 100 μm. Each dot represented an individual tick MT or MG. Data are presented as mean ± SEM (n = 6). Statistical significance was assessed by student *t*-test in A and C. ** p < 0.01, *** p < 0.001, **** p < 0.0001.

**Figure S5.**
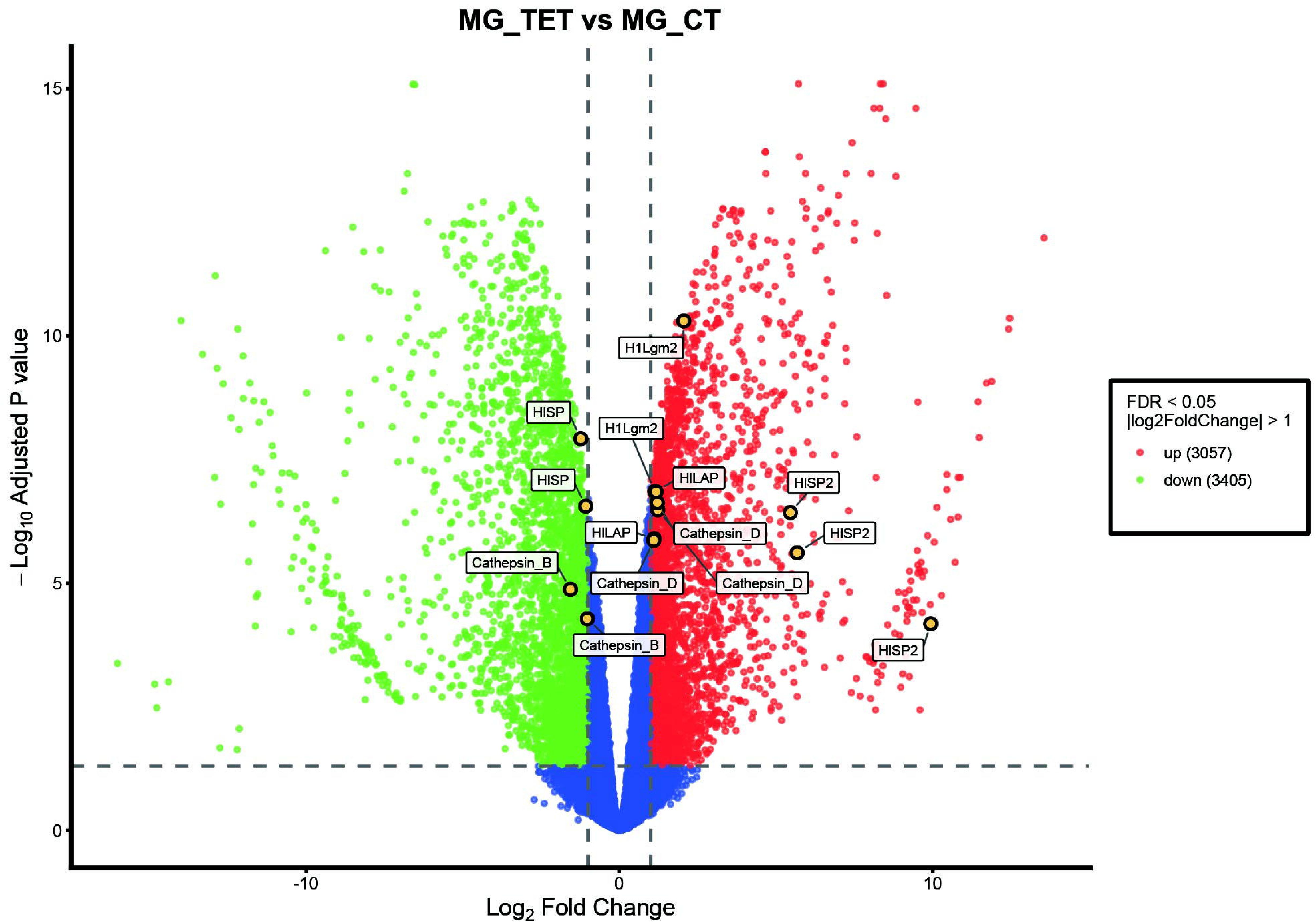
Volcano plots showing differential gene expression in the midgut. Differentially expressed genes in CLEs depletion-treated ticks compared with the 0.9% NaCl (CT) group. Red and green dots indicate significantly upregulated and downregulated genes in TET, respectively (adjusted *P* < 0.05), whereas blue dots indicate genes without significant changes.

**Figure S6.**
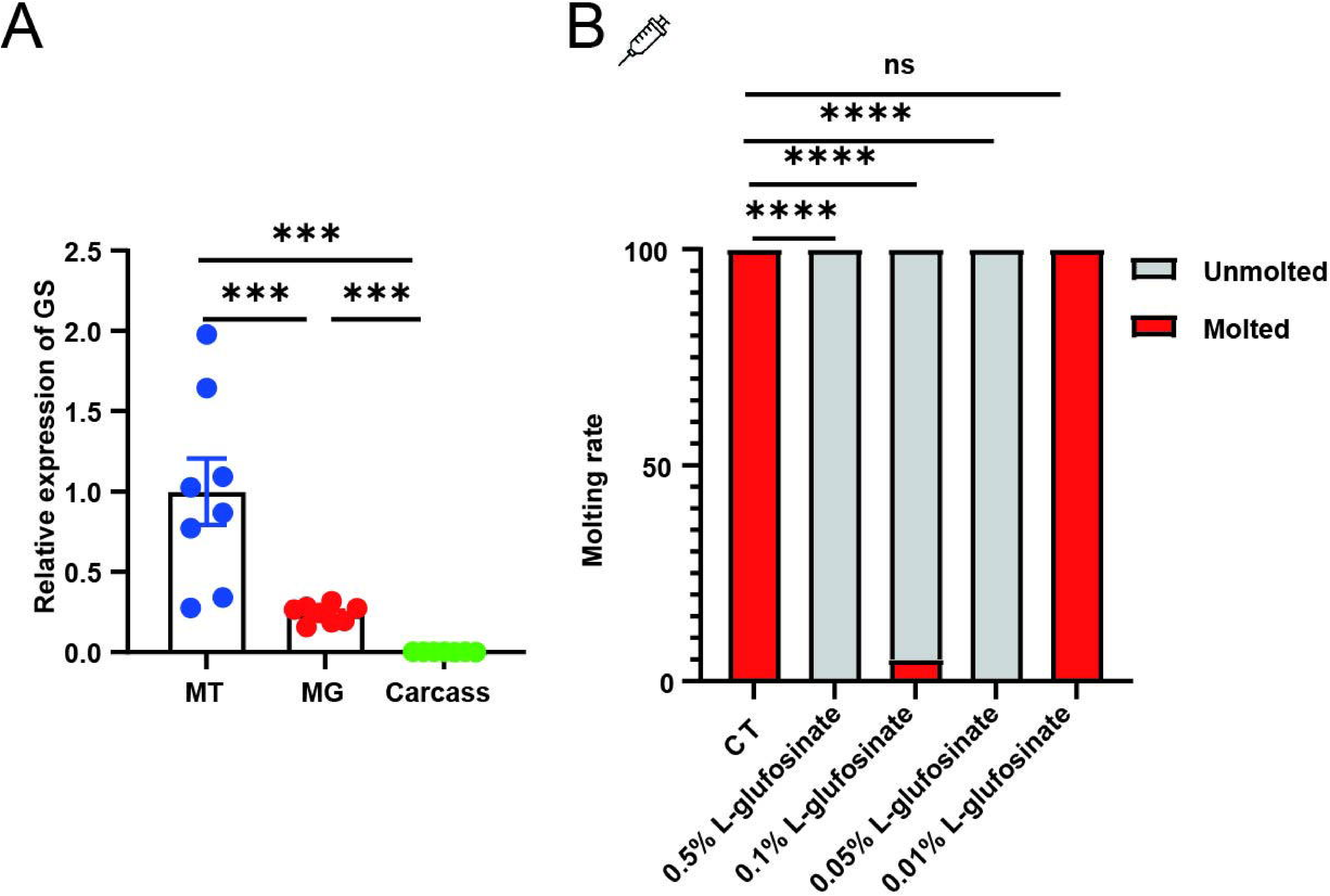
Inhibition of GS impairs tick post-feeding development. (A) Tissue specific expression of *GS* in fully engorged *H. longicornis*. Each dot represents one pooled sample of tissue from 10 ticks. Data are presented as mean ± SEM (n = 8-10). (B) Concentration -dependent mortality of ticks following L-glufosinate injection. Statistical significance was evaluated by one-way ANOVA in A and Fisher’s exact test in B. *** p < 0.001, **** p < 0.0001. ns, not significant.

Table S1. Untargeted metabolomics of MTs from control (CT) and tetracycline-treated (TET) nymphs.

Table S3. Primers used in this study.

## References

1. Farina, P., Bedini, S., and Conti, B. (2022). Multiple Functions of Malpighian Tubules in Insects: A Review. Insects 13. 10.3390/insects13111001.

2. Harrison, J.F. (2001). Insect acid-base physiology. Annu Rev Entomol 46, 221–250. 10.1146/annurev.ento.46.1.221.

3. Orchard, I., Al-Dailami, A.N., Leyria, J., and Lange, A.B. (2023). Malpighian tubules of Rhodnius prolixus: More than post-prandial diuresis. Front Insect Sci 3, 1167889. 10.3389/finsc.2023.1167889.

4. Benoit, J.B., and Denlinger, D.L. (2010). Meeting the challenges of on-host and off-host water balance in blood-feeding arthropods. J Insect Physiol 56, 1366–1376. 10.1016/j.jinsphys.2010.02.014.

5. Scaraffia, P.Y., Isoe, J., Murillo, A., and Wells, M.A. (2005). Ammonia metabolism in Aedes aegypti. Insect Biochem Mol Biol 35, 491–503. 10.1016/j.ibmb.2005.01.012.

6. Beyenbach, K.W., and Piermarini, P.M. (2011). Transcellular and paracellular pathways of transepithelial fluid secretion in Malpighian (renal) tubules of the yellow fever mosquito Aedes aegypti. Acta Physiol (Oxf) 202, 387–407. 10.1111/j.1748-1716.2010.02195.x.

7. Esquivel, C.J., Cassone, B.J., and Piermarini, P.M. (2016). A de novo transcriptome of the Malpighian tubules in non-blood-fed and blood-fed Asian tiger mosquitoes Aedes albopictus: insights into diuresis, detoxification, and blood meal processing. PeerJ 4, e1784. 10.7717/peerj.1784.

8. Piermarini, P.M., Esquivel, C.J., and Denton, J.S. (2017). Malpighian Tubules as Novel Targets for Mosquito Control. Int J Environ Res Public Health 14. 10.3390/ijerph14020111.

9. Reis, F., Kirsch, R., Pauchet, Y., Bauer, E., Bilz, L.C., Fukumori, K., Fukatsu, T., Kölsch, G., and Kaltenpoth, M. (2020). Bacterial symbionts support larval sap feeding and adult folivory in (semi-)aquatic reed beetles. Nat Commun 11, 2964. 10.1038/s41467-020-16687-7.

10. Crotti, E., Damiani, C., Pajoro, M., Gonella, E., Rizzi, A., Ricci, I., Negri, I., Scuppa, P., Rossi, P., Ballarini, P., et al. (2009). Asaia, a versatile acetic acid bacterial symbiont, capable of cross-colonizing insects of phylogenetically distant genera and orders. Environ Microbiol 11, 3252–3264. 10.1111/j.1462-2920.2009.02048.x.

11. Crotti, E., Rizzi, A., Chouaia, B., Ricci, I., Favia, G., Alma, A., Sacchi, L., Bourtzis, K., Mandrioli, M., Cherif, A., et al. (2010). Acetic acid bacteria, newly emerging symbionts of insects. Appl Environ Microbiol 76, 6963–6970. 10.1128/aem.01336-10.

12. Chavshin, A.R., Oshaghi, M.A., Vatandoost, H., Yakhchali, B., Zarenejad, F., and Terenius, O. (2015). Malpighian tubules are important determinants of Pseudomonas transstadial transmission and longtime persistence in Anopheles stephensi. Parasit Vectors 8, 36. 10.1186/s13071-015-0635-6.

13. Galay, R.L., Umemiya-Shirafuji, R., Mochizuki, M., Fujisaki, K., and Tanaka, T. (2015). Iron metabolism in hard ticks (Acari: Ixodidae): the antidote to their toxic diet. Parasitol Int 64, 182-189. 10.1016/j.parint.2014.12.005.

14. Reuben Kaufman, W. (2010). Ticks: physiological aspects with implications for pathogen transmission. Ticks Tick Borne Dis 1, 11–22. 10.1016/j.ttbdis.2009.12.001.

15. Hamdy, B.H. (1972). Biochemical and physiological studies of certain ticks (Ixodoidea). Nitrogenous excretory products of Argas (Persicargas) arboreus Kaiser, Hoogstraal & Kohls, and of other argasid and ixodid species. J Med Entomol 9, 346–350. 10.1093/jmedent/9.4.346.

16. Dantas-Torres, F. (2010). Biology and ecology of the brown dog tick, Rhipicephalus sanguineus. Parasit Vectors 3, 26. 10.1186/1756-3305-3-26.

17. Gottlieb, Y., Lalzar, I., and Klasson, L. (2015). Distinctive Genome Reduction Rates Revealed by Genomic Analyses of Two Coxiella-Like Endosymbionts in Ticks. Genome Biol Evol 7, 1779–1796. 10.1093/gbe/evv108.

18. Zhong, Z., Wang, K., and Wang, J. (2024). Tick symbiosis. Curr Opin Insect Sci 62, 101163. 10.1016/j.cois.2024.101163.

19. Zhong, J., Jasinskas, A., and Barbour, A.G. (2007). Antibiotic treatment of the tick vector Amblyomma americanum reduced reproductive fitness. PLoS One 2, e405. 10.1371/journal.pone.0000405.

20. Ben-Yosef, M., Rot, A., Mahagna, M., Kapri, E., Behar, A., and Gottlieb, Y. (2020). Coxiella-Like Endosymbiont of Rhipicephalus sanguineus Is Required for Physiological Processes During Ontogeny. Front Microbiol 11, 493. 10.3389/fmicb.2020.00493.

21. Duron, O., and Gottlieb, Y. (2020). Convergence of Nutritional Symbioses in Obligate Blood Feeders. Trends Parasitol 36, 816–825. 10.1016/j.pt.2020.07.007.

22. Zhang, X.Y., Li, S.S., Chen, K.L., Yang, C., Zhou, X.J., Liu, J.Z., and Zhang, Y.K. (2022). Growth dynamics and tissue localization of a Coxiella-like endosymbiont in the tick Haemaphysalis longicornis. Ticks Tick Borne Dis 13, 102005. 10.1016/j.ttbdis.2022.102005.

23. Zhong, Z., Zhong, T., Peng, Y., Zhou, X., Wang, Z., Tang, H., and Wang, J. (2021). Symbiont-regulated serotonin biosynthesis modulates tick feeding activity. Cell Host Microbe 29, 1545–1557.e1544. 10.1016/j.chom.2021.08.011.

24. Niessink, T., Giesen, T., Efdé, M., Comarniceanu, A., Janssen, M., Otto, C., and Jansen, T.L. (2023). Test characteristics of Raman spectroscopy integrated with polarized light microscopy for the diagnosis of acute gouty arthritis. Joint Bone Spine 90, 105611. 10.1016/j.jbspin.2023.105611.

25. Dou, T., Holman, A.P., Hays, S.R., Donaldson, T.G., Goff, N., Teel, P.D., and Kurouski, D. (2024). Species identification of adult ixodid ticks by Raman spectroscopy of their feces. Parasit Vectors 17, 43. 10.1186/s13071-023-06091-7.

26. Grenacher, S., Kröber, T., Guerin, P.M., and Vlimant, M. (2001). Behavioural and chemoreceptor cell responses of the tick, Ixodes ricinus, to its own faeces and faecal constituents. Exp Appl Acarol 25, 641–660. 10.1023/a:1016145805759.

27. Ducker, G.S., and Rabinowitz, J.D. (2017). One-Carbon Metabolism in Health and Disease. Cell Metab 25, 27–42. 10.1016/j.cmet.2016.08.009.

28. Baggott, J.E., and Tamura, T. (2015). Folate-Dependent Purine Nucleotide Biosynthesis in Humans. Adv Nutr 6, 564–571. 10.3945/an.115.008300.

29. Smith, T.A., Driscoll, T., Gillespie, J.J., and Raghavan, R. (2015). A Coxiella-like endosymbiont is a potential vitamin source for the Lone Star tick. Genome Biol Evol 7, 831–838. 10.1093/gbe/evv016.

30. Rainio, M.J., Ruuskanen, S., Helander, M., Saikkonen, K., Saloniemi, I., and Puigbò, P. (2021). Adaptation of bacteria to glyphosate: a microevolutionary perspective of the enzyme 5-enolpyruvylshikimate-3-phosphate synthase. Environ Microbiol Rep 13, 309–316. 10.1111/1758-2229.12931.

31. Tong, R., Jing, F., Li, Y., Pan, L., Yu, X., Zhang, N., and Liao, Q. (2025). Mechanisms of intestinal DNA damage and inflammation induced by ammonia nitrogen exposure in Litopenaeus vannamei. Comp Biochem Physiol C Toxicol Pharmacol 287, 110070. 10.1016/j.cbpc.2024.110070.

32. Durant, A.C., and Donini, A. (2024). Ammonia transport in the excretory system of mosquito larvae (Aedes aegypti): Rh protein expression and the transcriptome of the rectum. Comp Biochem Physiol A Mol Integr Physiol 294, 111649. 10.1016/j.cbpa.2024.111649.

33. Weihrauch, D., Donini, A., and O’Donnell, M.J. (2012). Ammonia transport by terrestrial and aquatic insects. J Insect Physiol 58, 473–487. 10.1016/j.jinsphys.2011.11.005.

34. Valavanidis, A., Vlachogianni, T., and Fiotakis, C. (2009). 8-hydroxy-2’-deoxyguanosine (8-OHdG): A critical biomarker of oxidative stress and carcinogenesis. J Environ Sci Health C Environ Carcinog Ecotoxicol Rev 27, 120–139. 10.1080/10590500902885684.

35. Horn, M., Nussbaumerová, M., Sanda, M., Kovárová, Z., Srba, J., Franta, Z., Sojka, D., Bogyo, M., Caffrey, C.R., Kopácek, P., and Mares, M. (2009). Hemoglobin digestion in blood-feeding ticks: mapping a multipeptidase pathway by functional proteomics. Chem Biol 16, 1053–1063. 10.1016/j.chembiol.2009.09.009.

36. Mercado-Curiel, R.F., Ávila-Ramírez, M.L., Palmer, G.H., and Brayton, K.A. (2014). Identification of Rhipicephalus microplus genes that modulate the infection rate of the rickettsia Anaplasma marginale. PLoS One 9, e91062. 10.1371/journal.pone.0091062.

37. Wang, P., Song, C., Lu, X., and Lu, Y. (2024). Seizure as the main presenting manifestation of three patients with acute glufosinate-ammonium poisoning. J Zhejiang Univ Sci B 25, 354–358. 10.1631/jzus.B2300469.

38. Zheng, W., Fu, J., Huang, J., Wen, Y., Fang, S., Yang, X., and Xia, Q. (2025). Coxiella R1 symbiont regulates the Asian long-horned tick on its reproduction and development. Vet Parasitol 336, 110456. 10.1016/j.vetpar.2025.110456.

39. Zhang, C.M., Li, N.X., Zhang, T.T., Qiu, Z.X., Li, Y., Li, L.W., and Liu, J.Z. (2017). Endosymbiont CLS-HI plays a role in reproduction and development of Haemaphysalis longicornis. Exp Appl Acarol 73, 429–438. 10.1007/s10493-017-0194-y.

40. Guizzo, M.G., Parizi, L.F., Nunes, R.D., Schama, R., Albano, R.M., Tirloni, L., Oldiges, D.P., Vieira, R.P., Oliveira, W.H.C., Leite, M.S., et al. (2017). A Coxiella mutualist symbiont is essential to the development of Rhipicephalus microplus. Sci Rep 7, 17554. 10.1038/s41598-017-17309-x.

41. Weihrauch, D., and O’Donnell, M.J. (2021). Mechanisms of nitrogen excretion in insects. Curr Opin Insect Sci 47, 25–30. 10.1016/j.cois.2021.02.007.

42. Hamdy, B.H. (1973). Biochemical and physiological studies of certain ticks (Ixodoidea). Cycle of nitrogenous excretion in Argas (Persicargas) arboreus Kaiser, Hoogstraal & Kohls (Argasidae). J Med Entomol 10, 53–57. 10.1093/jmedent/10.1.53.

43. Koh, K., Shiraishi, S., and Uchida, T.A. (1989). Physiological phases of nymphal molting defined by mobility, body weight decrease, and excretion in Haemaphysalis longicornis (Acari: Ixodidae). J Med Entomol 26, 77-80. 10.1093/jmedent/26.1.77.

44. Cong, Y., Du, C., Wang, M., Jiang, Z., Ye, T., Zhang, Y., Qiao, B., and Wang, M. (2020). Determination, Construction, and Evaluation of Ternary and Quaternary Solid–Liquid Phase Equilibrium of Uric Acid, Adenine, and Guanine in Water. Journal of Chemical & Engineering Data 65, 2133–2143. 10.1021/acs.jced.9b01207.

45. Fattar, N., Louni, M., Buysse, M., Floriano, A.M., Bertaux, J., Cantereau, A., Rivero, A., Bruley, M., McCoy, K.D., Delafont, V., et al. (2025). Evolutionary Convergence of Nutritional Symbionts in Ticks. Environ Microbiol Rep 17, e70120. 10.1111/1758-2229.70120.

46. Hunter, D.J., Torkelson, J.L., Bodnar, J., Mortazavi, B., Laurent, T., Deason, J., Thephavongsa, K., and Zhong, J. (2015). The Rickettsia Endosymbiont of Ixodes pacificus Contains All the Genes of De Novo Folate Biosynthesis. PLoS One 10, e0144552. 10.1371/journal.pone.0144552.

47. Gillespie, J.J., Joardar, V., Williams, K.P., Driscoll, T., Hostetler, J.B., Nordberg, E., Shukla, M., Walenz, B., Hill, C.A., Nene, V.M., et al. (2012). A Rickettsia genome overrun by mobile genetic elements provides insight into the acquisition of genes characteristic of an obligate intracellular lifestyle. J Bacteriol 194, 376–394. 10.1128/jb.06244-11.

48. Azagi, T., Klement, E., Perlman, G., Lustig, Y., Mumcuoglu, K.Y., Apanaskevich, D.A., and Gottlieb, Y. (2017). Francisella-Like Endosymbionts and Rickettsia Species in Local and Imported Hyalomma Ticks. Appl Environ Microbiol 83. 10.1128/aem.01302-17.

49. Liu, J.N., Yu, Z.J., Liu, L.M., Li, N.X., Wang, R.R., Zhang, C.M., and Liu, J.Z. (2016). Identification, Distribution and Population Dynamics of Francisella-like Endosymbiont in Haemaphysalis doenitzi (Acari: Ixodidae). Sci Rep 6, 35178. 10.1038/srep35178.

50. Wang, M., Zhu, D., Dai, J., Zhong, Z., Zhang, Y., and Wang, J. (2018). Tissue Localization and Variation of Major Symbionts in Haemaphysalis longicornis, Rhipicephalus haemaphysaloides, and Dermacentor silvarum in China. Appl Environ Microbiol 84. 10.1128/aem.00029-18.

51. Scaraffia, P.Y., Zhang, Q., Wysocki, V.H., Isoe, J., and Wells, M.A. (2006). Analysis of whole body ammonia metabolism in Aedes aegypti using [15N]-labeled compounds and mass spectrometry. Insect Biochem Mol Biol 36, 614–622. 10.1016/j.ibmb.2006.05.003.

52. Holmes, D.S., and Bonner, J. (1973). Preparation, molecular weight, base composition, and secondary structure of giant nuclear ribonucleic acid. Biochemistry 12, 2330–2338. 10.1021/bi00736a023.

53. Lalzar, I., Friedmann, Y., and Gottlieb, Y. (2014). Tissue tropism and vertical transmission of Coxiella in Rhipicephalus sanguineus and Rhipicephalus turanicus ticks. Environ Microbiol 16, 3657–3668. 10.1111/1462-2920.12455.

54. Langmead, B., and Salzberg, S.L. (2012). Fast gapped-read alignment with Bowtie 2. Nat Methods 9, 357–359. 10.1038/nmeth.1923.

55. Wood, D.E., Lu, J., and Langmead, B. (2019). Improved metagenomic analysis with Kraken 2. Genome Biol 20, 257. 10.1186/s13059-019-1891-0.

56. Ginestet, C. (2011). ggplot2: Elegant Graphics for Data Analysis. Journal of the Royal Statistical Society Series A: Statistics in Society 174, 245–246. 10.1111/j.1467-985X.2010.00676_9.x.

57. Thakur, V. (2024). RNA-Seq Data Analysis for Differential Gene Expression Using HISAT2-StringTie-Ballgown Pipeline. Methods Mol Biol 2812, 101–113. 10.1007/978-1-0716-3886-6_5.

58. Love, M.I., Huber, W., and Anders, S. (2014). Moderated estimation of fold change and dispersion for RNA-seq data with DESeq2. Genome Biol 15, 550. 10.1186/s13059-014-0550-8.

